# Reconsidering microglial synaptic engulfment in Alzheimer’s disease

**DOI:** 10.64898/2026.12.11.773407

**Authors:** Sunghwan Ko, Sarah Ray, Patrycja Swiergiel, Ewa Poljanska, Jillian E.J. Cox, Aryan Kapila, William M. Kennedy, Sarai Badillo, Angela Smith, Lauren HerrNeckar, Mallory Forsgren, Trinity Reedy, Sean R. Janovic, Roberto Santín-Márquez, Michael B. Stout, Willard M. Freeman, Michael J. Beckstead, Heather Rice, Claire Delpirou-Nouh, J. Iker Etchegaray, Sarah R. Ocañas

## Abstract

Excessive microglial engulfment of synapses is widely considered a mechanism of synaptic loss and cognitive decline in Alzheimer’s disease [1–4], motivating therapeutic strategies aimed at suppressing pathological phagocytosis. However, microglia continuously interact with synapses to maintain neuronal circuit function under physiological conditions [5–12], and whether the transition from homeostatic to disease-associated states [13, 14] compromises these physiological functions remains poorly understood. Here we show that, contrary to the prevailing paradigm, amyloid-β pathology reduces rather than increases microglial synaptic cargo. Using complementary functional assays, intracellular flow cytometry, and three-dimensional imaging, we demonstrate that amyloid-β reduces synaptic cargo accumulation in adult microglia and that synaptic material is preferentially associated with homeostatic rather than plaque-associated microglia *in vivo*. We further developed SNAP-SHOT (*Synaptic Neuronal RNA Assessment in Phagocytosis via Single-cell High-throughput Omics Technology*), a transcriptomic framework that leverages cargo-associated RNA [15, 16] to resolve functional heterogeneity among microglia. We identify a population of synaptic cargo-containing microglia with distinct phagocytic and regulatory programs that is consistently diminished across independent models of amyloid pathology and natural aging, but not tau pathology alone. These findings challenge a central paradigm of Alzheimer’s disease pathogenesis and reveal that heightened microglial reactivity can coincide with diminished synaptic cargo. The loss of physiological microglia-synapse interactions may contribute to neuronal circuit dysfunction, calling into question therapeutic strategies aimed at broadly suppressing microglial phagocytosis. More broadly, our findings challenge the prevailing emphasis on the acquisition of pathological immune functions and highlight the loss of physiological immune functions as a potentially fundamental feature of aging and disease.

## INTRODUCTION

Microglia are the resident immune cells of the central nervous system (CNS) and maintain brain homeostasis through immune surveillance, synaptic remodeling, and clearance of apoptotic cells and cellular debris [12, 17–21]. During development, microglial synaptic pruning is essential for establishment and refinement of neuronal circuits [5, 7, 22, 23]. These interactions persist in the adult brain, where microglia contribute to synaptic remodeling, neuronal plasticity, and maintenance of functional neural networks [8–10, 24–26]. Microglia also clear apoptotic cells within adult neurogenic regions [27–29] and influence the integration and synaptic maturation of newly generated neurons [29–33]. Thus, microglial uptake of neuronal materials in the adult brain is not inherently pathological but is a critical component of CNS homeostasis.

Microglial phagocytosis has been increasingly implicated in aging [34–36] and neurological disorders [37–41], including Alzheimer’s disease (AD) [1, 42–44], in which excessive synaptic engulfment is widely considered a mechanism of synaptic loss and cognitive decline [1–4]. Genetic and experimental evidence has established microglia as central regulators of AD susceptibility and pathogenesis [45–48]. In response to amyloid β (Aβ) deposition and other pathological stimuli, microglia transition from homeostatic states toward diverse reactive phenotypes [14, 48–52], including disease-associated microglia (DAM) and interferon-response microglia (IRM), characterized by altered inflammatory, metabolic, and phagocytic programs [13, 53]. While considerable attention has focused on the acquisition of pathological functions during these transitions, far less is known about the consequences of losing physiological functions. Heightened microglial reactivity may therefore come at the expense of essential homeostatic activities, including the maintenance of neuronal circuits.

A major barrier to addressing this question has been the difficulty in simultaneously resolving microglial cargo and molecular identity. FEAST (Flow Cytometric Engulfment Assay for Specific Target Proteins) and related approaches now enable quantification of endogenous synaptic proteins within microglia [54, 55] but provide limited resolution of the molecular programs associated with synaptic cargo handling. Previous studies have demonstrated that RNA from internalized cellular material can be detected within the transcriptome of the engulfing cell [16, 56, 57]. Building on these observations, we developed SNAP-SHOT (*Synaptic Neuronal RNA Assessment in Phagocytosis via Single-cell High-throughput Omics Technology*), an analytical framework that leverages synaptic RNA signatures within single-cell microglial transcriptomes to characterize transcriptional states associated with synaptic cargo, identify candidate regulators, and compare functional programs across independent datasets.

Here, we combined primary microglial culture assays, FEAST, three-dimensional imaging, and SNAP-SHOT to investigate how amyloid pathology alters microglial synaptic cargo handling. Contrary to the prevailing paradigm, we found that microglia contained less synaptic material in the presence of Aβ and that synaptic cargo was preferentially associated with homeostatic phenotypic markers rather than disease-associated microglial states. This reduction was conserved across independent models of amyloid pathology and natural aging, but not tau pathology alone. Together, these findings challenge the prevailing emphasis on excessive microglial synaptic engulfment in AD and identify the loss of physiological microglia-synapse interactions as a potentially overlooked contributor to neuronal circuit dysfunction in aging and neurodegeneration.

## RESULTS

### Amyloid-β exposure alters synaptic cargo handling in adult primary microglia

Excessive microglial engulfment of synaptic material has been proposed to contribute to synapse loss in AD. To test whether Aβ promotes synaptic engulfment, we incubated adult primary mixed glial cultures, isolated from cortex and hippocampus, with synaptosomes in the presence or absence of Aβ_42_ peptides (pAβ) or fibrils (fAβ) and then quantified synaptosomal abundance by flow cytometry (**Fig. 1a-d, Supplementary Fig. 1-2**). Microglia were identified by co-expression of CD11b and CD45 (**Fig. 1b, Supplementary Fig. 2b**). Synaptosomes were labeled with the pH sensitive dye CypHer5E, which fluoresces when internalized to acidic intracellular compartments, and cytochalasin D (CytoD) treatment served as a phagocytic inhibition control to establish background fluorescence (**Supplementary Fig. 2c**).

**Fig. 1.**
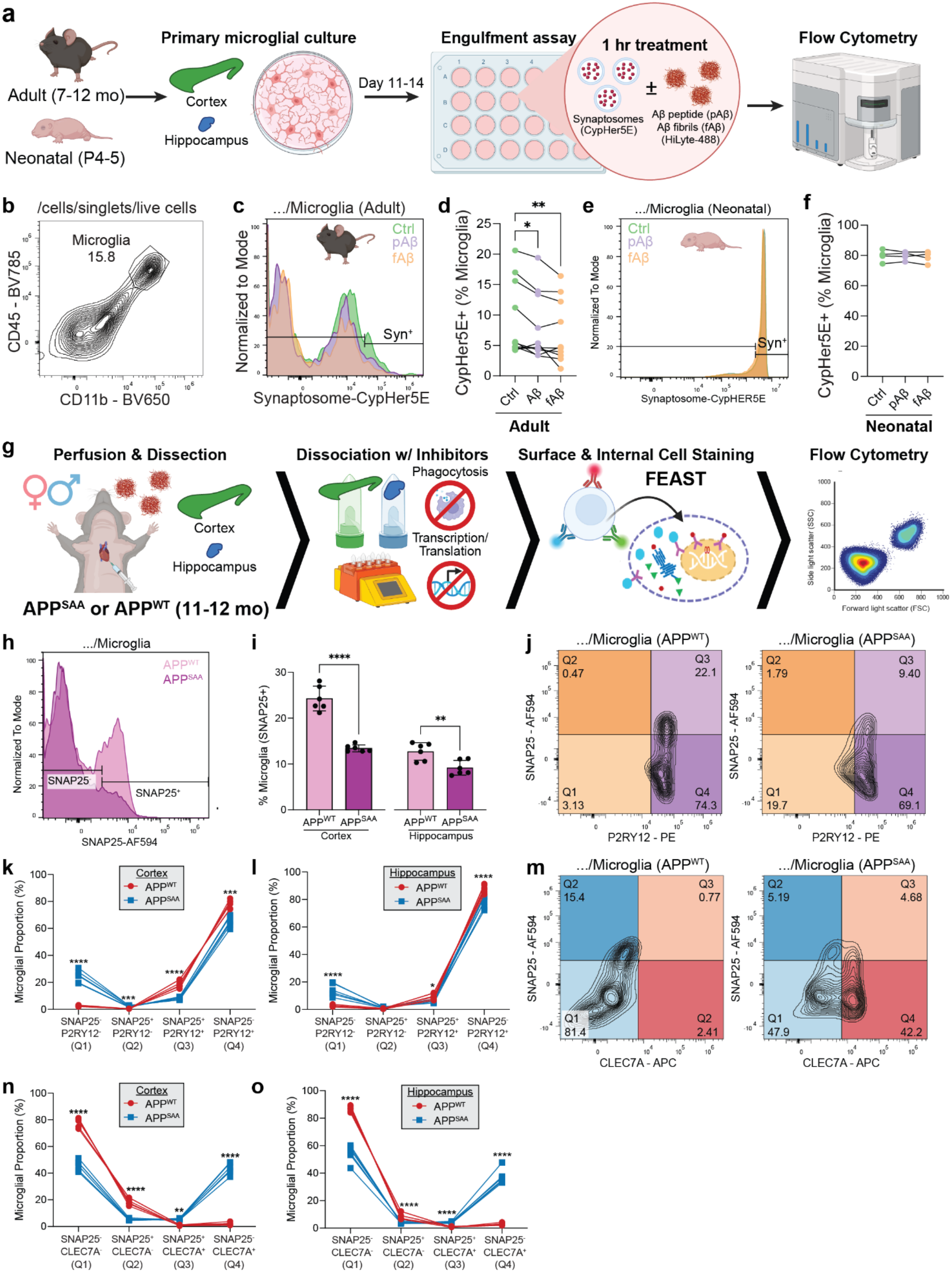
Amyloid-β reduces microglial synaptic cargo acquisition *in vitro* and synaptic cargo abundance *in vivo*. **a,** Experimental workflow for assessing synaptosome engulfment by primary microglia isolated from adult (7-12 months) or neonatal (postnatal day 4-5) mice. At 11-14 days in culture, microglia were incubated for 1 h with CypHer5E-labelled synaptosomes in the presence or absence of amyloid-β peptide (pAβ) or fibrils (fAβ), followed by flow cytometry. **b,** Representative flow cytometry gating strategy for identification of CD11b^+^CD45^mid^ microglia. **c-d,** Representative fluorescence histograms (**c**) and quantification of the percentage of CypHer5E⁺ microglia (**d**) following Aβ exposure in adult primary microglial cultures. **e-f,** Representative fluorescence histograms (**e**) and quantification of the percentage of CypHer5E⁺ microglia (**f**) following Aβ exposure in neonatal primary microglial cultures. **g,** Experimental workflow for quantifying endogenous microglial synaptic cargo using FEAST in 11-12-month-old APP^WT^ and APP^SAA^ mice. Cortical and hippocampal tissues were dissociated in the presence of inhibitors of phagocytosis, transcription and translation to preserve *in vivo* cellular states and cargo abundance, followed by surface and intracellular immunostaining. **h-i,** Representative histograms of intracellular SNAP25 immunofluorescence (**h**) and quantification of SNAP25⁺ microglia in the cortex and hippocampus (**i**). **j-l,** Representative contour plots of P2RY12 and intracellular SNAP25 immunofluorescence (**j**) and quantification of microglial populations stratified by SNAP25 and P2RY12 expression in the cortex (**k**) and hippocampus (**l**) of APP^WT^ and APP^SAA^ mice. **m-o,** Representative contour plots of CLEC7A and intracellular SNAP25 immunofluorescence (**m**) and quantification of microglial populations stratified by SNAP25 and CLEC7A expression in the cortex (**n**) and hippocampus (**o**) of APP^WT^ and APP^SAA^ mice. For **d-f**, each point represents an independent biological replicate from adult (n = 10) or neonatal (n = 4) cultures, with connecting lines indicating microglia derived from the same animal across treatment conditions. Statistical comparisons were performed using repeated-measures one-way ANOVA with Tukey’s multiple-comparisons test. For flow cytometry analysis of **i,k,l,n,o**, each point represents an individual animal (n=6). Bars represent mean ± SD. Data for (**i**) was analyzed using Welch’s t-test, and (**k),(l),(n),(o)** were analyzed using repeated-measures two-way ANOVA with Tukey’s multiple-comparisons test, \**p*<0.05, \*\**p <* 0.01, \*\*\**p <* 0.001, \*\*\*\**p <* 0.0001.

Contrary to the hypothesis that Aβ enhances microglial synaptic engulfment, both pAβ and fAβ significantly reduced the proportion of synaptosome-containing microglia (**Fig. 1c-d**), whereas only fAβ significantly reduced microglial synaptosome mean fluorescence intensity (MFI) (**Supplementary Fig. 2d**). These findings demonstrate that acute Aβ exposure reduces, rather than increases, the accumulation of synaptosomal material in adult microglia. We next asked whether this response was shared by microglia derived from earlier developmental stages. Neonatal microglia exhibited substantially greater baseline synaptosome uptake, with approximately 80% of microglia classified as synaptosome-containing (**Fig. 1e-f**). However, neither pAβ nor fAβ significantly altered the proportion of synaptosome-containing neonatal microglia (**Fig. 1f**) or synaptosome MFI (**Supplementary Fig. 2g**). Similarly, Aβ exposure did not significantly affect the proportion of synaptosome-positive cells or fluorescence intensity in immortalized microglial-like BV2 cells (**Supplementary Fig. 2h-l**).

Together, these findings raise the possibility that Aβ exposure alters the substrate preference of adult microglia, reducing their interactions with synaptic material in favor of amyloid-associated substrates. In contrast, neonatal microglia may maintain synaptic cargo acquisition due to their prominent role in developmental synaptic remodeling, whereas BV2 cells may lack the phenotypic plasticity or microenvironmental signals required for this response. Alternatively, these differences may reflect baseline phagocytic capacity, intracellular cargo processing, or differences in culture conditions. These observations highlight developmental stage, microglial phenotype, and cellular environment as potential determinants of phagocytic responses to Aβ, prompting us to investigate whether similar alterations occur in the adult brain during amyloid pathology.

### Microglial synaptic cargo is reduced in response to amyloid pathology and preferentially associated with homeostatic phenotypes

To determine if microglial synaptic cargo is similarly reduced *in vivo* in response to amyloid, we performed FEAST [54] on cortical and hippocampal microglia from adult APP^WT^ and APP^SAA^ mice to quantify intracellular synaptic material and determine its association with specific microglial phenotypes (**Fig. 1g**). SNAP25 was selected as a presynaptic cargo marker because of previous evidence of robust intracellular detection in microglia [54]. After excluding debris, doublets, autofluorescent events, and dead cells, microglia were identified as CD11b^+^CD45^mid^ cells (**Supplementary Fig. 3a-b**). Consistent with our primary culture findings, the proportion of SNAP25^+^ microglia (**Figure 1i**) and SNAP25 MFI (**Supplementary Fig. 3c**) of SNAP25-positive microglia was significantly reduced in both the cortex and hippocampus of APP^SAA^ mice as compared to APP^WT^ controls. No significant sex differences in the proportion of SNAP25^+^ microglia were observed (**Supplementary Fig. 3d**), and sexes were combined for subsequent analyses. Additionally, comparison of surface and intracellular staining in adult (12 mo) APP^WT^ mice demonstrated minimal surface SNAP25 labeling but robust intracellular detection, further supporting the intracellular localization of SNAP25 within microglia (**Supplementary Fig. 3e-f**).

Given the potential importance of microglial phenotypic state in determining responses to Aβ, we next investigated whether synaptic cargo was preferentially associated with homeostatic or disease-associated microglia. Microglia were characterized based on P2RY12 and CLEC7A expression (**Supplementary Fig. 3g**). Microglia from APP^WT^ mice were predominantly homeostatic (P2RY12^high^CLEC7A^low^), whereas APP^SAA^ mice exhibited a marked reduction in homeostatic microglia accompanied by increased proportions of disease-associated microglia (P2RY12^high^CLEC7A^high^ and P2RY12^low^CLEC7A^high^) (**Supplementary Fig. 3h-i**). The P2RY12^high^CLEC7A^high^ may represent Stage 1 DAMs, whereas the P2RY12^low^CLEC7A^high^ population is more consistent with a Stage 2 DAM-like phenotype [13, 58].

The broader distribution of microglial phenotypes within the APP^SAA^ brain allowed us to assess if there was preferential association of synaptic cargo among phenotypes. In APP^SAA^ hippocampus and cortex, SNAP25^+^ microglia were significantly enriched within the P2RY12^high^ population compared with the P2RY12^low^ population (**Figure 1j-l**). In contrast, SNAP25^+^ microglia were not preferentially associated with CLEC7A^low^ or CLEC7A^high^ populations (**Figure 1m-o**). In summary, a decrease in synaptic cargo was more strongly associated with loss of homeostatic marker expression (P2RY12) than the gain of disease-associated marker expression (CLEC7A).

Together, these findings demonstrate that microglial synaptic cargo is reduced during amyloid pathology and preferentially associated with microglia retaining homeostatic characteristics. This suggests that synaptic cargo abundance may diminish as microglia transition away from homeostatic phenotypes. To further validate these findings, we next used three-dimensional confocal imaging to examine the intracellular localization of synaptic material and determine whether reduced microglial synaptic cargo could be explained by changes in substrate availability.

### Three-dimensional imaging confirms reduced microglial synaptic cargo and its lysosomal localization

To provide *in situ* validation of our primary culture and FEAST findings, we performed three-dimensional confocal imaging of cortical and hippocampal tissues from adult APP^WT^ and APP^SAA^ mice (**Figure 2a**). Three-dimensional reconstructions confirmed the presence of SNAP25^+^ puncta within microglia (IBA1^+^) (**Figure 2b**). Quantitative analysis revealed significant reductions in both the proportion of SNAP25-containing microglia and SNAP25 volume per microglia in the cortex and hippocampus of APP^SAA^ mice compared to APP^WT^ (**Figure 2c-d**). Further analyses demonstrated that these reductions occurred across cortical and hippocampal subregions, although their magnitude varied (**Supplementary Fig. 4a-b**).

**Fig. 2:**
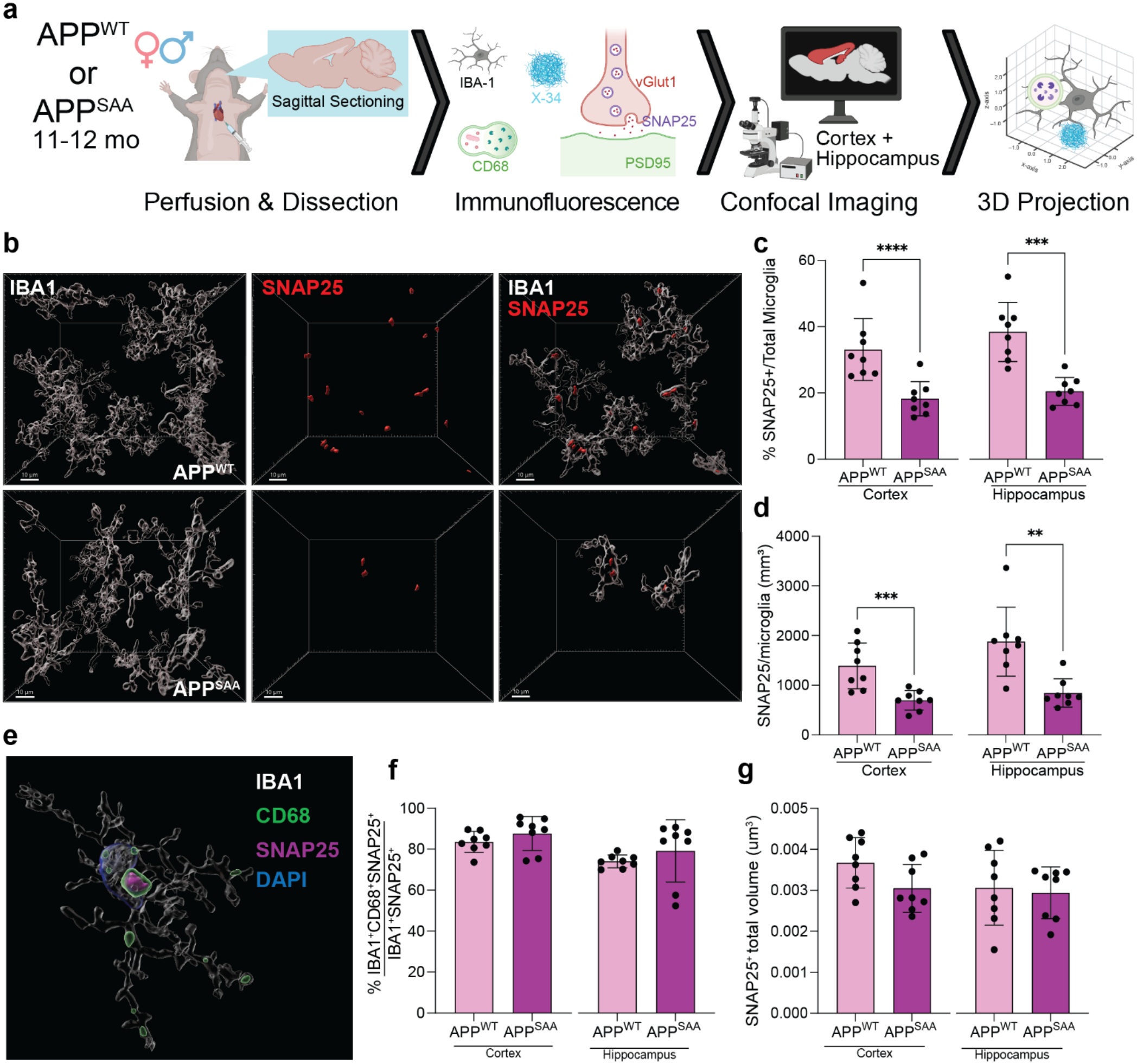
Three-dimensional imaging confirms reduced microglial synaptic cargo and its lysosomal localization. **a,** Schematic representation of experimental design. At 11-12 mo, hippocampus and cortex tissue from the C57BL/6J and APP^SAA^ mice were subjected for immunofluorescence and confocal imaging analyses. **b,** Representative three-dimensional confocal reconstructions showing IBA1^+^ microglia (white) and intracellular SNAP25-puncta (red) within microglia. **c,** Quantification of the percentage of SNAP25-containing microglia and **d,** intracellular SNAP25 volume per microglia in cortex and hippocampus of APP^WT^ and APP^SAA^ mice (n=8). **e,** Representative three-dimensional confocal reconstruction of IBA1^+^ microglia (white) containing SNAP25 (magenta) within CD68^+^ (green) lysosomal compartments. DAPI nucleus is shown in blue. **f,** Percent colocalization of SNAP25 with CD68 within IBA1^+^ microglia. **g,** Overall SNAP25 volume normalized to tissue volume in the cortex and hippocampus of APP^WT^ and APP^SAA^ mice. Each point represents an individual animal (n=8). Bars represent mean ± SD. Data were analyzed using Welch’s t-test, \*\**p <* 0.01, \*\*\**p <* 0.001, \*\*\*\**p <* 0.0001.

To determine whether internalized synaptic material localized to lysosomal compartments, we examined SNAP25 colocalization within CD68^+^ compartments. Three-dimensional reconstructions identified SNAP25^+^ puncta within CD68^+^ compartments of IBA1^+^ microglia (**Figure 2e**). A substantial proportion of microglial SNAP25 colocalized with CD68 in both APP^WT^ and APP^SAA^ mice, with no significant differences between genotypes in either the cortex or hippocampus (**Figure 2f**). Thus, despite reduced overall microglial synaptic cargo, the relative proportion associated with CD68^+^ compartments did not significantly differ during amyloid pathology.

We next asked whether reduced microglial synaptic cargo in APP^SAA^ mice could be explained by decreased availability of synaptic material within the surrounding tissue. Despite significantly reduced intracellular SNAP25 within microglia, no significant differences in total tissue SNAP25 volume were detected between APP^WT^ and APP^SAA^ mice in either the cortex or hippocampus (**Figure 2g**). Subregional analyses supported these findings, with comparable SNAP25-CD68 colocalization and tissue SNAP25 abundance across cortical and hippocampal subregions (**Supplementary Fig. 4c-d**).

Together, these imaging findings independently confirm reduced intracellular synaptic material in APPSAA microglia and establish its localization within lysosomal compartments. Importantly, this reduction occurs without a detectable reduction in overall tissue SNAP25 abundance, suggesting that diminished microglial synaptic cargo is not simply attributable to reduced substrate availability. Combined with our primary culture and FEAST findings, these results support altered microglial handling of synaptic material during amyloid pathology and prompted us to investigate the molecular characteristics of microglia containing synaptic cargo.

### SNAP-SHOT identifies synapse-containing microglia with distinct transcriptional signatures

To investigate the molecular signatures of synapse-containing microglia and determine how these populations change in response to amyloid pathology, we developed SNAP-SHOT (*Synaptic Neuronal RNA Assessment in Phagocytosis via Single-cell High-throughput Omics Technology*), a transcriptome-based approach for identifying microglia containing synaptic RNA signatures in single-cell RNA sequencing (scRNA-seq) datasets. SNAP-SHOT leverages the detection of non-microglial transcripts within individual microglia as potential molecular signatures of intracellular cargo, enabling simultaneous characterization of cargo composition and microglial transcriptional identity. Following ambient RNA correction and doublet removal, unsupervised clustering identifies microglial populations enriched for coordinated non-microglial RNA signatures. Reference gene signatures are then used to infer the cellular and subcellular origins of the associated cargo, while comparisons with other microglial populations identify associated transcriptional and regulatory programs. Because cytoplasmic cargo-associated RNA is expected to be poorly captured following nuclear isolation, SNAP-SHOT is better suited to whole-cell than single-nucleus RNA sequencing (snRNA-seq).

We applied SNAP-SHOT to scRNA-seq data generated from hippocampal and cortical tissues from 11-13 mo APP^WT^ and APP^SAA^ mice (**Figure 3a, Extended Data Table 1**). Unsupervised clustering identified the major CNS cell populations, from which microglia were identified using established lineage markers and subsetted for further analysis (**Supplementary Fig. 5a-b**). Reclustering resolved seven microglial populations, including two homeostatic clusters (Homeostatic A and B; *P2ry12*, *Tmem119*, *Hexb*), Stage 1 and Stage 2 disease-associated microglia (S1 and S2 DAM; *Axl*, *Apoe, Trem2*), interferon-response microglia (IRM; *Ifit1*, *Isg15*, *Irf1*), and two populations distinguished by enrichment of neuronal (*Snap25*-containing; *Snap25*, *Dlg4*, *Nrgn*) or astrocytic transcripts (Slc1a2-containing; *Slc1a2*, *Sparcl1*, *Aldoc*) (**Figure 3b-c**). The *Snap25*-containing and *Slc1a2*-containing clusters were designated according to their enriched non-microglial RNA signatures rather than representing distinct microglial lineages.

**Fig. 3:**
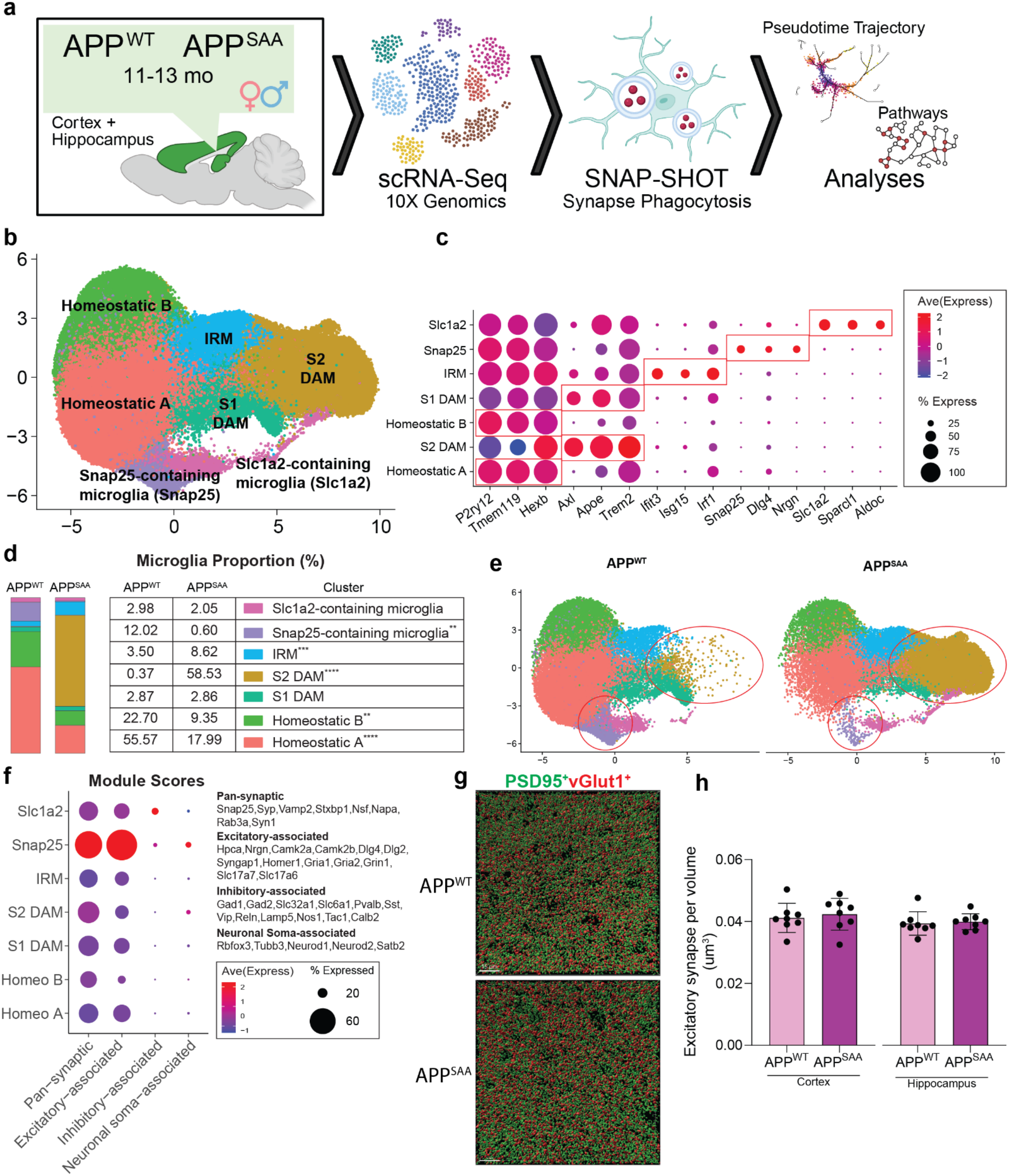
SNAP-SHOT identifies synapse-containing microglia with distinct transcriptional signatures. **a,** Schematic representation of experimental design. At 11-13 mo, hippocampus and cortex tissues from the C57BL/6J (APP^WT^) and APP^SAA^ mice (n=8-16) were subjected for scRNA-seq analysis. **b,** UMAP plot visualization of microglial clusters. Throughout the figure, microglial clusters are designated as Homeostatic A, Homeostatic B, Stage 1 disease-associated microglia (S1 DAM), Stage 2 DAM (S2 DAM), interferon-response microglia (IRM), SNAP25-containing microglia (Snap25), and Slc1a2-containing microglia (Slc1a2). **c,** Dot plot showing the expression of known microglial cell and synaptic marker genes. **d,** Percentages of microglial clusters (APP^WT^ (n=8) and APP^SAA^ mice (n=16), Welch’s t-test, \*\**p <* 0.01, \*\*\**p <* 0.001, \*\*\*\**p <* 0.0001). **e,** UMAP plot showing microglial clusters by group (color coding as in (D)). Two populations with the major differences between APP^WT^ and APP^SAA^ (SNAP25-containing microglia and S2 DAM) are marked in red. **f,** Dot plot showing module scores across microglial clusters for predefined pan-synaptic, excitatory-associated synaptic, inhibitory-associated synaptic, and neuronal soma-associated gene signatures. **g,** Representative three-dimensional confocal reconstruction of excitatory synapses in APP^WT^ and APP^SAA^ mice brain tissue. PSD95 (green) and vGlut1 (red) were used as postsynaptic and presynaptic markers, respectively, with their colocalization representing excitatory synapses. **h,** Excitatory synapse volume normalized to tissue volume in the cortex and hippocampus of APP^WT^ and APP^SAA^ mice. Each point represents an individual animal (n=8). Bars represent mean ± SD. Data were analyzed using Welch’s t-test.

As expected, amyloid pathology induced substantial changes in microglial phenotypic state, including reduced proportions of homeostatic microglia and increased proportions of reactive microglia in APP^SAA^ brains compared to APP^WT^ (**Figure 3d-e**). Notably, the proportion of *Snap25*-containing microglia was reduced in APP^SAA^ brains compared to APP^WT^ controls, consistent with our protein level findings, with no significant sex differences detected in the *Snap25* cluster (**Supplementary Fig. 5c**). However, 4-vinylcyclohexene diepoxide (VCD)-induced ovarian failure was associated with a reduction in the proportion of *Snap25*-containing microglia, suggesting that reproductive hormonal status may influence microglial synaptic cargo handling (**Supplementary Fig. 5d-e**).

To characterize the neuronal material associated with *Snap25*-containing microglia, we calculated module scores using predefined pan-synaptic, excitatory synaptic, inhibitory synaptic, and neuronal soma-associated gene signatures [59, 60]. *Snap25*-containing microglia exhibited the strongest enrichment for pan-synaptic and excitatory-associated transcripts, whereas inhibitory-associated synaptic and neuronal soma-associated signatures were comparatively less enriched (**Figure 3f**), consistent with preferential association with excitatory synaptic material. Given this enrichment, we next investigated whether reduced microglial synaptic cargo could reflect decreased excitatory synapse abundance in APP^SAA^ mice. Excitatory synapses were quantified by colocalization of the presynaptic marker VGLUT1 and postsynaptic marker PSD95 (**Figure 3g, Supplementary Fig. 6a-b**). Notably, no significant differences in excitatory synapse volume was detected between APP^WT^ and APP^SAA^ mice in either the cortex or hippocampus (**Figure 3h**), despite the marked reduction in *Snap25*-containing microglia. Similarly, no significant differences were detected at the subregional level (**Supplementary Fig. 6c**).

Together, these findings identify a microglial population associated with predominantly excitatory synaptic RNA signatures that is reduced during amyloid pathology despite comparable overall excitatory synapse abundance. The parallel reductions in this population and homeostatic microglia further suggest that synaptic cargo is preferentially associated with homeostatic microglial functions, prompting us to investigate the transcriptional programs distinguishing synaptic cargo-containing microglia from disease-associated states.

### Synapse-containing microglia exhibit distinct homeostatic and phagocytic transcriptional programs

Having identified a microglial population enriched for synaptic RNA signatures that declined in response to amyloid pathology, we next investigated the molecular programs distinguishing these cells from reactive microglial states. Therefore, we performed Ingenuity Pathway Analysis (IPA) comparing *Snap25*-containing microglia with homeostatic, disease-associated, and interferon-response microglia (**Figure 4a**). SNARE signaling was consistently predicted to be activated across all three comparisons, likely reflecting the enrichment of neuronal transcripts associated with synaptic cargo. Notably, P2Y purinergic receptor and estrogen receptor-mediated signaling were also consistently predicted to be activated in Snap25-containing microglia, relative to other homeostatic microglia, highlighting candidate pathways that may regulate physiological microglia-synapse interactions. Relative to DAM and IRM, *Snap25*-containing microglia exhibited predicted activation of integrin, TGF-β, VEGF, and Hippo signaling, alongside predicted inhibition of antigen presentation and interferon signaling.

**Fig. 4:**
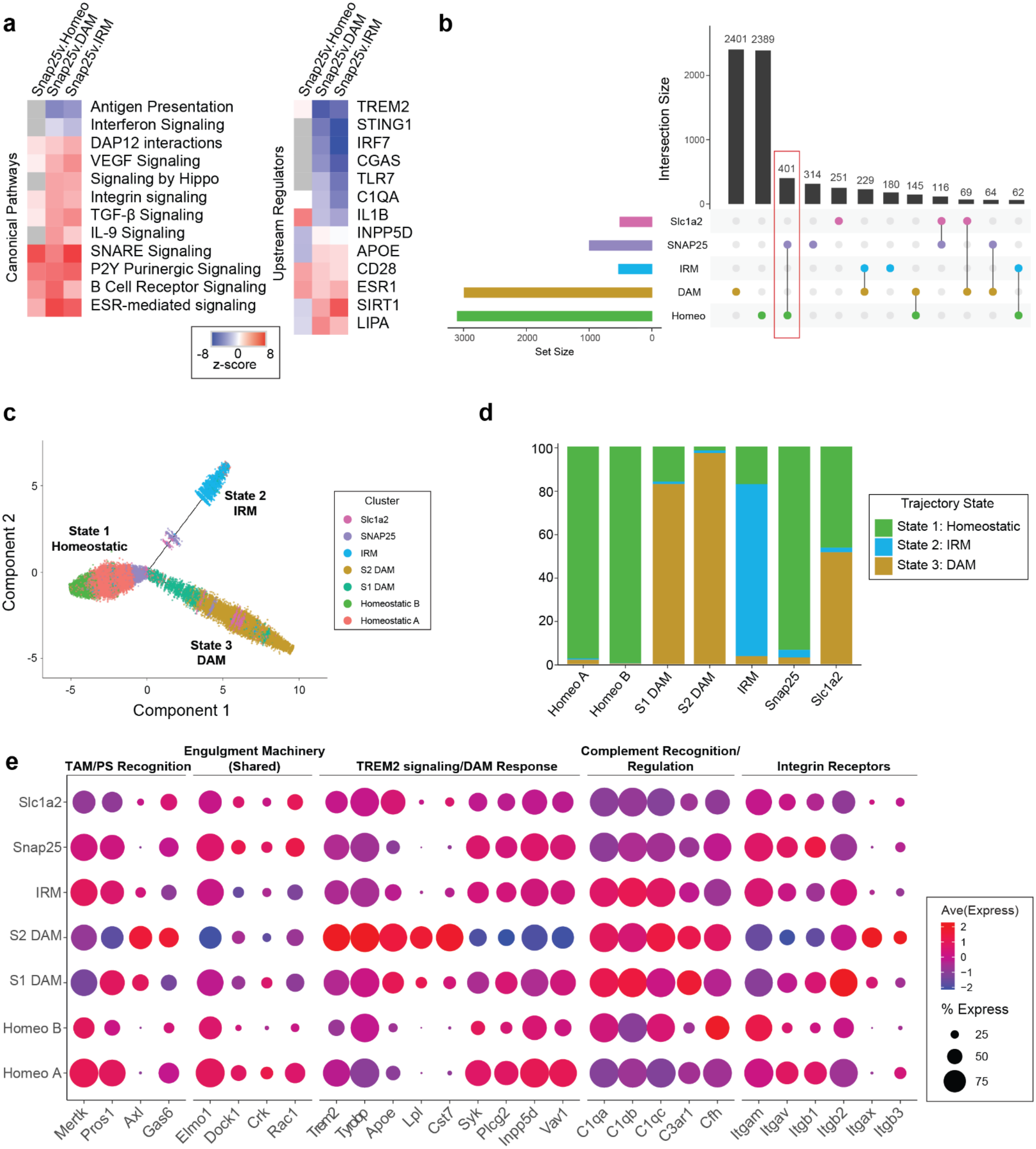
Synapse-containing microglia exhibit distinct homeostatic and phagocytic transcriptional programs. **a,** Ingenuity pathway analysis (IPA) of canonical pathways and upstream regulators between SNAP25-containing microglia and homeostatic (Homeo), disease-associated microglia (DAM), and interferon-response microglia (IRM) (adj p<0.05). Bars represent activation *z*-scores, with positive and negative values indicating predicted activation and inhibition, respectively. **b,** UpSet plot showing the overlap of marker genes among Homeo, DAM, IRM, SNAP25-containing (*Snap25*), and Slc1a2-containing (*Slc1a2*) microglial clusters identified by single-cell RNA sequencing. Vertical bars indicate the number of differentially expressed genes within each intersection, whereas horizontal bars represent the total number of marker genes in each cluster. Red box indicates the comparison of marker genes between SNAP25-containing and homeostatic microglia. **c,** Plot of cell trajectories for all microglial cells, obtained by a semi-supervised pseudotime ordering with Monocle 3. Microglia are grouped into three states (State 1: Homeostatic; State 2: IRM; State 3: DAM), where homeostatic microglia progress toward two separate cell fates. **d,** Distribution of individual microglia clusters across the three trajectory states. **e,** Dot plot showing the expression of genes involved in phosphatidylserine (PS) recognition and TAM receptor signaling, engulfment machinery, TREM2 signaling and DAM responses, complement recognition and regulation, and integrin-mediated phagocytosis across the identified microglial clusters.

Consistent with these findings, upstream regulator analysis predicted reduced activity of TREM2, STING1, IRF7, CGAS, and TLR7 relative to DAM and IRM, while identifying ESR1, SIRT1, and LIPA as candidate regulators of the molecular phenotype associated with synaptic cargo. Notably, C1QA was also predicted to be inhibited in *Snap25*-containing microglia compared to DAM and IRM, suggesting that the transcriptomic profile associated with the detected synaptic cargo may differ from complement-associated programs implicated in pathological synapse elimination. Comparisons of *Snap25*-containing microglia with all other microglial clusters combined similarly associated *Snap25*-containing population with synaptic and homeostatic pathways and distinguished their upstream regulatory profile from reactive microglial states (**Supplementary Fig. 6d**).

To further define the relationship between *Snap25*-containing microglia and established microglial states, we compared marker genes across transcriptional clusters. UpSet analysis demonstrated that the *Snap25*-containing microglia shared the greatest number of marker genes with homeostatic microglia and showed comparatively limited overlap with DAM and IRM clusters (**Figure 4b**). We next used semi-supervised pseudotime analysis to examine relationships between *Snap25*-containing microglia and inferred transitions toward reactive states. Trajectory analysis identified a homeostatic root state with two branches corresponding to DAM and IRM clusters (**Figure 4c**) [13, 14, 53, 61]. Mapping individual clusters onto this trajectory revealed that *Snap25*-containing microglia localized predominantly within the homeostatic branch (State 1), alongside both homeostatic clusters, whereas IRM and DAM occupied their respective reactive branches (**Figure 4d**).

To further investigate the molecular mechanisms that may distinguish physiological synaptic cargo handling from disease-associated phagocytic responses, we examined the expression of genes involved in substrate recognition, engulfment machinery, TREM2 signaling, complement recognition and regulation, and integrin-mediated interactions (**Figure 4e**). *Snap25*-containing microglia exhibited relatively high expression of genes involved in phosphatidylserine recognition through TAM receptor signaling (*Mertk*, *Pros1*) and downstream engulfment machinery (*Elmo1*, *Dock1*, *Crk*, and *Rac1*), with expression patterns broadly resembling those of Homeostatic A microglia. In contrast, S2 DAM exhibited reduced expression of several of these genes alongside increased *Axl*, *Trem2*, *Tyrobp*, *Apoe*, *Lpl*, and *Cst7*, suggesting a shift toward phagocytic and lipid-handling programs associated with reactive microglial states. Despite lower expression of several DAM-associated genes, *Snap25*-containing microglia retained relatively high expression of downstream signaling components, including *Syk*, *Plcg2*, *Inpp5d*, and *Vav1*.

Furthermore, *Snap25*-containing microglia exhibited comparatively lower expression of complement components (*C1qa*, *C1qb*, and *C1qc*) than reactive microglia, while maintaining expression of several integrin receptors, including *Itgam*, *Itgav*, and *Itgb1*. Particularly notable was the relatively high expression of complement components in S2 DAM alongside reduced *Itgam* (CD11b) and increased *Itgax* (CD11c) expression. CD11b and CD11c form distinct complement receptors (CR3 and CR4, respectively) through association with CD18. These transcriptional differences raise the possibility that increased complement expression occurs alongside altered recognition of complement-opsonized substrates. Collectively, these patterns are consistent with a reorganization of phagocytic recognition and signaling programs rather than a uniform increase in phagocytic activity.

Overall, these analyses demonstrate that synaptic cargo-associated microglia exhibit predominantly homeostatic transcriptional characteristics and identify candidate molecular pathways that may distinguish their interactions with synaptic material from those of disease-associated microglia. Notably, differences in complement-associated transcriptional and predicted regulatory programs raise the possibility that physiological synaptic cargo handling involves molecular pathways distinct from those implicated in pathological synapse elimination. Combined with our FEAST findings, these results support a model in which synaptic cargo is preferentially associated with microglia retaining homeostatic characteristics and becomes diminished as microglial populations shift toward reactive states during amyloid pathology.

### Amyloid containing and plaque-associated microglia exhibit reduced synaptic cargo

Our findings suggest that synaptic cargo is preferentially associated with homeostatic microglia and becomes diminished during disease-associated phenotypic remodeling. Given the potential shift in microglial substrate preference during amyloid pathology, we next investigated whether microglia containing Aβ or associated with amyloid plaques exhibit reduced synaptic cargo. To identify microglia containing detectable fibrillar Aβ, mice were systemically administered methoxy-X04 (MX04) prior to tissue collection. As expected, flow cytometry identified MX04^+^ microglia in APP^SAA^ cortex and hippocampus that were not detected in APP^WT^ controls (**Figure 5a-b**, **Supplementary Fig. 7a**). In parallel, three-dimensional confocal imaging of X-34-labeled amyloid plaques enabled identification of plaque-associated and non-plaque-associated microglia in APP^SAA^ brains but not APP^WT^ (**Figure 5c-d, Supplementary Fig. 7c**).

**Fig. 5:**
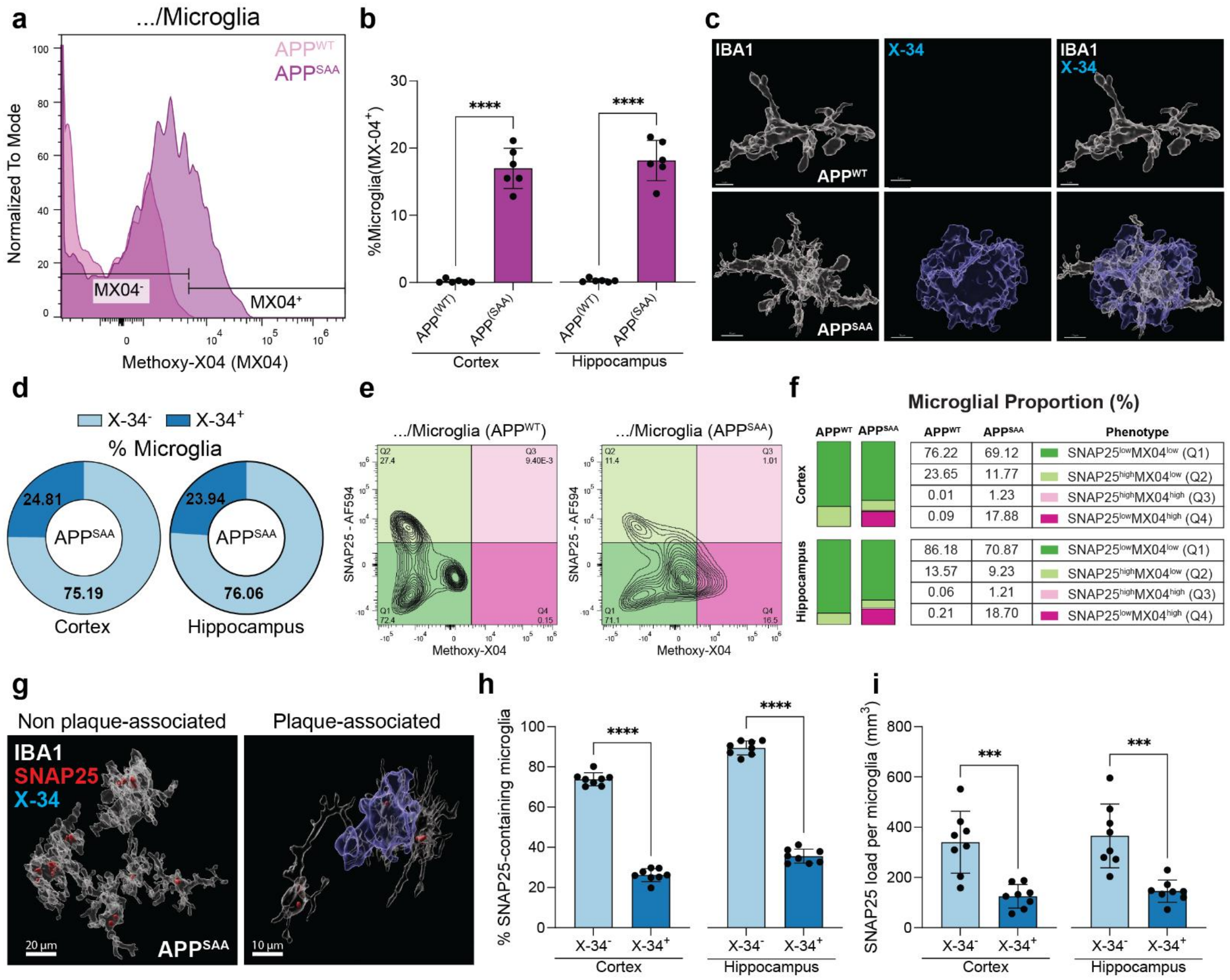
Amyloid plaque-associated microglia exhibit reduced synaptic cargo. **a,** Representative flow cytometry histogram showing MX04 fluorescence within total microglia from APP^WT^ and APP^SAA^ mice. **b,** Quantification of MX04^+^ microglia in the cortex and hippocampus tissue of APP^WT^ and APP^SAA^ mice. **c,** Representative three-dimensional reconstructions of IBA1^+^ microglia and X-34-labeled amyloid plaques from APP^WT^ and APP^SAA^ mice. **d,** Immunofluorescence validation of X-34^-^ and X-34^+^ microglia in APP^SAA^ mice. **e,** Representative flow cytometry contour plots showing SNAP25 and MX04 fluorescence within total microglia from APP^WT^ and APP^SAA^ mice. **f,** Quantification of microglial populations based on SNAP25 and MX04 fluorescence in the cortex and hippocampus, with the proportions (%) provided in the accompanying table. The statistical comparison is between APP^WT^ and APP^SAA^ mice. **g,** Representative three-dimensional reconstructions of non-plaque-associated (X-34^−^) and plaque-associated (X-34^+^) microglia from APP^SAA^ mice. **h,** Quantification of the percentage of SNAP25-containing microglia among X-34^−^ and X-34^+^ microglia in the cortex and hippocampus of APP^SAA^ mice. **i,** Quantification of SNAP25 load per microglia among X-34^−^ and X-34^+^ microglia in the cortex and hippocampus of APP^SAA^ mice. Each point represents an individual animal for flow cytometry (n=6) and immunofluorescence (n=8). Bars represent mean ± SD. Data were analyzed using paired t-test, \*\*\**p <* 0.001, \*\*\*\**p <* 0.0001.

We next assessed the relationship between Aβ and synaptic cargo within individual microglia. SNAP25^high^ microglia were predominantly represented within the MX04^−^ population in both the cortex and hippocampus (**Figure 5e-f**, **Supplementary Fig. 7b**). Consistent with these observations, three-dimensional imaging revealed that the proportion of SNAP25-containing microglia was significantly reduced among plaque-associated compared with non-plaque-associated microglia in both the cortex and hippocampus (**Figure 5g-h, Supplementary Fig. 7d**). Similarly, intracellular SNAP25 volume per microglia was significantly reduced in plaque-associated microglia in both brain regions (**Figure 5i**), although the magnitude of this reduction varied across subregions (**Supplementary Fig. 7e**).

Together, these complementary approaches reveal an inverse association between microglial amyloid and synaptic cargo. These findings raise the possibility that disease-associated microglial responses to amyloid pathology occur at the expense of physiological interactions with synaptic material, potentially reflecting altered substrate recognition or intracellular cargo processing.

### Independent scRNA-seq datasets reproduce the homeostatic-associated synaptic signature and its reduction with amyloid pathology

To determine whether the synapse-containing microglia identified by SNAP-SHOT were reproducible across independent studies and specific to amyloid pathology, we integrated publicly available rodent scRNA-seq datasets encompassing WT, Aβ, tau, and combined Aβ + tau conditions (**Extended Data Table 1**). Unsupervised clustering identified established homeostatic (Homeostatic A, B, and C), disease-associated (S1 and S2 DAM), interferon-response (IRM), proliferative, and other microglial populations, together with a population enriched for neuronal transcripts (*Snap25*-containing microglia) (**Figure 6a-b**). Notably, an *ex vivo*-activated microglial cluster based on previously described gene expression signatures [62, 63] was predominantly derived from datasets in which transcriptional and translational inhibitors were not used during the preparation of single-cell suspensions (**Extended Data Table 1**).

**Figure 6.**
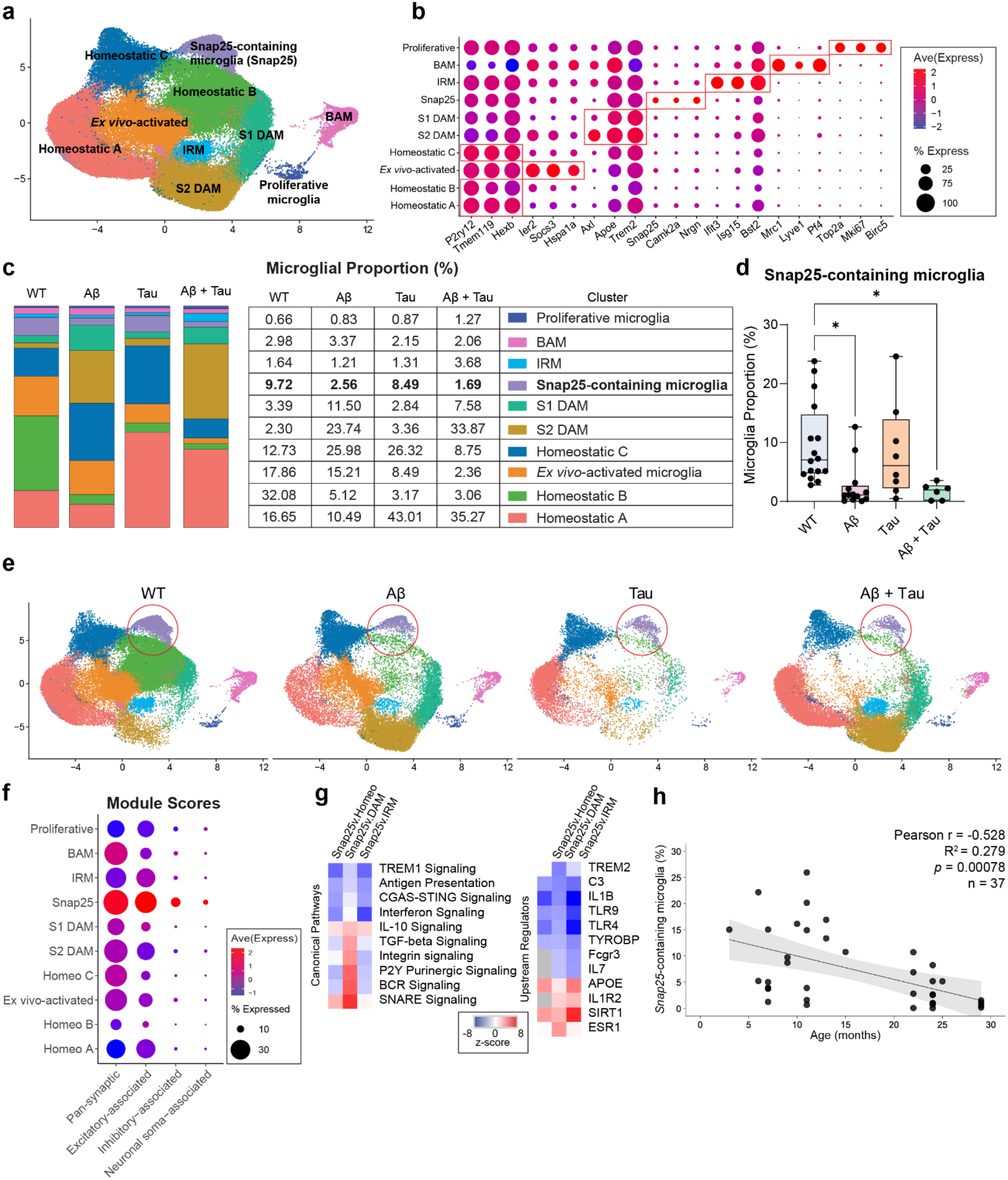
Independent scRNA-seq datasets reproduce the homeostatic-associated synaptic signature and its reduction with amyloid pathology. **a,** UMAP visualization of microglial clusters from integrated publicly available scRNA-seq datasets encompassing wild-type (WT, n=16), amyloid-β (Aβ, n=13), tau (n=8), and combined Aβ + tau (n=6) pathological conditions. Throughout the figure, microglial clusters are designated as Homeostatic A, Homeostatic B, *ex vivo*-activated, Homeostatic C, Stage 2 disease-associated microglia (S2 DAM), Stage 1 DAM (S1 DAM), interferon-response microglia (IRM), SNAP25-containing microglia (Snap25), proliferative microglia (proliferative), and border-associated macrophages (BAM). **b,** Dot plot showing the expression of established microglial and synaptic marker genes across the identified clusters. **c,** Stacked bars showing microglial composition across pathological conditions, with the corresponding proportions (%) provided in the accompanying table. **d,** Comparison of the proportion of SNAP25-containing microglia across pathological conditions (one-way ANOVA with Tukey’s multiple-comparisons test, \**p* < 0.05, bars represent mean ± SD). **e,** UMAP visualization stratified by pathological condition. Cells are colored according to the cluster identities defined in (A), with red circles indicating the region occupied predominantly by SNAP25-containing microglia. **f,** Dot plot showing module scores across microglial clusters for predefined pan-synaptic, excitatory-associated synaptic, inhibitory-associated synaptic, and neuronal soma-associated gene signatures. **g,** IPA comparison of SNAP25-containing microglia with homeostatic (Homeo), disease-associated microglia (DAM), and interferon-response microglia (IRM) (|log2FC|>0.25, adj p<0.05). Bars represent activation *z*-scores, with positive and negative values indicating predicted activation and inhibition, respectively. **h,** Age-associated decline in the proportion of *Snap25*-containing microglia in wild-type mice (3–29 months; n = 37; two-sided Pearson correlation, r = −0.528, R² = 0.279, P = 0.00078). Shading represents the 95% confidence interval of the fitted linear regression.

Consistent with our APP^SAA^ dataset, amyloid pathology was associated with reduced proportions of Homeostatic B microglia and increased proportions of S1 DAMs in Aβ compared with WT, whereas S2 DAMs were increased in both Aβ and Aβ + tau conditions (**Supplementary Fig. 8a**). Notably, the proportion of *Snap25*-containing microglia was significantly reduced in datasets containing Aβ pathology compared with WT controls (**Figure 6c-e**). No significant reduction was detected in the tau-only models examined. These findings independently reproduce the reduction in the relative abundance of synaptic RNA-associated microglia during amyloid pathology and suggest that this alteration is more closely associated with Aβ accumulation than tau pathology alone.

We next examined whether *Snap25*-containing microglia retained similar molecular characteristics across datasets. Consistent with our primary analysis, this population exhibited enrichment of pan- and excitatory-associated synaptic gene signatures relative to inhibitory-associated synaptic and neuronal soma-associated signatures (**Figure 6f**). Pathway and upstream regulator analyses similarly reproduced predicted inhibition of inflammatory signaling and TREM2-associated regulatory activity, alongside predicted activation of TGF-β, integrin, and P2Y purinergic receptor signaling and identification of SIRT1 and ESR1 as candidate regulators (**Fig. 6g**). Predicted activation of SNARE signaling was again observed, likely reflecting the contribution of neuronal cargo-associated transcripts. Additional IPA comparisons against all other microglial populations supported these findings and identified BDNF-associated regulatory activity alongside predicted inhibition of inflammatory and complement-associated regulators (**Supplementary Fig. 7b**). Furthermore, phagocytosis-associated gene expression reproduced the homeostatic-like transcriptional profile of *Snap25*-containing microglia, distinct from the TREM2-associated and complement-related programs enriched in S2 DAM (**Supplementary Fig. 7c**).

To determine whether reduced synaptic RNA-associated microglia also occur during natural aging, we applied SNAP-SHOT to an independent scRNA-seq dataset from younger and advanced-aged (27-31 month-old) mice [58] (GSE349359). The proportion of Snap25-containing microglia was significantly reduced in aged mice (**Fig. 6h**), indicating that this phenomenon is not unique to amyloid pathology but is also observed during natural aging.

Together, these analyses establish the utility of SNAP-SHOT across independent scRNA-seq datasets and demonstrate that reduced proportions of Snap25-containing microglia are reproducible across mouse models of amyloid pathology but are not observed in the tau-only models examined. The conservation of transcriptional and predicted regulatory programs across datasets further identifies candidate molecular pathways that may regulate physiological microglial synaptic cargo handling. Importantly, the reduction in Snap25-containing microglia during natural aging suggests that altered synaptic cargo handling may reflect a broader loss of homeostatic microglial functions rather than a phenomenon unique to amyloid pathology.

## DISCUSSION

The prevailing model of microglial contributions to synaptic dysfunction in AD emphasizes aberrant activation and excessive synaptic removal. In contrast, our findings show that Aβ pathology reduces microglial synaptic cargo and that synaptic material is preferentially associated with homeostatic rather than disease-associated microglia. Across complementary functional, flow cytometric, imaging, and transcriptomic approaches, we demonstrate that increased microglial reactivity can coincide with diminished synaptic cargo. The consistency of these findings across independent amyloid-containing models, together with similar reductions during natural aging, suggests that the loss of physiological microglial functions may represent an underappreciated feature of brain aging and AD pathogenesis. Rather than viewing microglial dysfunction exclusively through the acquisition of detrimental activities, our findings highlight the potential consequences of losing essential homeostatic functions during disease-associated remodeling.

A substantial body of literature supports complement-mediated synapse elimination as a contributor to synaptic dysfunction in AD. Seminal studies demonstrated that soluble Aβ oligomers promote C1q deposition and C3/CR3-dependent microglial synaptic engulfment during early amyloid pathology, with complement inhibition protecting against synaptic loss and impaired hippocampal plasticity [1]. These findings build upon the established role of complement in developmental synaptic refinement [7] and have been extended by studies identifying neuronal activity and microenvironmental signals, including perivascular SPP1, as regulators of synaptic engulfment [2, 64]. Collectively, these studies provide compelling evidence that aberrant activation of complement-dependent engulfment pathways can contribute to pathological synapse loss. However, the consequences of complement activation vary across disease models and ages. C3 deficiency protected against synapse loss and cognitive impairment in aged APP/PS1 mice despite increased amyloid deposition [65], whereas C3 deletion in another APP transgenic model exacerbated amyloid accumulation and neuronal loss [66]. Furthermore, increased synaptic C1q deposition does not necessarily coincide with increased microglial synaptic cargo, and C5aR1 inhibition can reduce synaptic engulfment without substantially altering C1q deposition [67]. These observations indicate that complement deposition alone is insufficient to predict microglial responses to synaptic material. Complement-independent mechanisms of microglial synaptic engulfment have also been demonstrated in the hippocampus under physiological and inflammatory conditions, although these findings have not been directly established in AD models [68].

Our findings do not preclude complement-mediated elimination of vulnerable synapses but challenge the generalization that amyloid pathology broadly enhances microglial synaptic engulfment. Differences in mouse models, chronological age, disease stage, and anatomical sampling may contribute to the contrasting observations. Many foundational studies examined acute soluble Aβ exposure or relatively young mice during early amyloid pathology, whereas our analyses primarily examined middle-aged APP^SAA^ mice with established pathology. Differences between APP-overexpressing transgenic and APP knock-in models, as well as the distinct kinetics and composition of amyloid pathology across models, may contribute to divergent microglial responses. Chronological age represents an additional consideration independent of pathological burden, particularly given our observation that synaptic cargo-associated microglia decline during natural aging. Methodological differences may also influence these comparisons, including the selection of synaptic markers, intracellular compartments, normalization strategies, and microglial identification. For example, increased lysosomal Homer1 was reported within P2RY12^+^ microglia in the hippocampal stratum lacunosum-moleculare of pre-plaque App^NL-F^ mice [2]. P2RY12-based identification and reconstruction may differentially represent microglial phenotypes as P2RY12 expression declines during disease-associated activation. Collectively, these considerations highlight the importance of distinguishing localized, stage-specific changes from broader alterations in microglial synaptic cargo across aging and disease progression.

Importantly, pathological synaptic elimination does not necessarily reflect a generalized increase in synaptic cargo acquisition. TREM2-dependent recognition of phosphatidylserine-exposing, hyperactive synapses can attenuate neuronal hyperactivity [69], suggesting that pathological alterations in synapses themselves influence their susceptibility to microglial removal. Furthermore, complement-dependent synaptic elimination in tauopathy involves both microglia and astrocytes, with differences in their acquisition of excitatory and inhibitory synaptic material [3]. Our observation that synaptic cargo is preferentially associated with microglia retaining homeostatic characteristics, rather than those containing Aβ or associated with plaques, raises the possibility that pathological substrate recognition occurs alongside diminished physiological synaptic remodeling. Thus, excessive elimination of selectively vulnerable synapses and impaired homeostatic microglia-synapse interactions may represent distinct, potentially concurrent consequences of microglial dysfunction in AD.

Our transcriptional analyses provide potential molecular explanations for this functional heterogeneity. Synaptic cargo-containing microglia exhibited relatively high expression of *Mertk*, *Elmo1*, and *Rac1*, which participate in substrate recognition, cytoskeletal remodeling, and internalization. In contrast, S2 DAMs exhibited increased expression of *Axl*, *Trem2*, *Tyrobp*, *Apoe*, *Lpl*, and *Cst7*, reflecting the increase in disease-associated phagocytic and lipid-handling programs. Particularly notable was the increased expression of *C1qa*, *C1qb*, and *C1qc* in S2 DAMs despite their reduced association with synaptic cargo. This was accompanied by relatively lower *Itgam* and higher *Itgax* expression, encoding components of complement receptors CR3 and CR4, respectively, which exhibit distinct interactions with complement-opsonized substrates [70]. These findings raise the possibility that increased complement production occurs alongside changes in complement receptor-mediated recognition or downstream internalization machinery. Although transcriptional differences do not establish receptor abundance, activity, or complement dependence, they identify candidate mechanisms through which disease-associated microglial transitions may alter substrate preference rather than uniformly increase or suppress phagocytosis.

The preferential association of synaptic cargo with P2RY12^high^ microglia is particularly relevant given the physiological contributions of microglia to neuronal plasticity. Microglia participate in presynaptic remodeling through trogocytosis [71] and support experience-dependent plasticity and spine formation through mechanisms involving P2RY12 and BDNF [12, 72]. These observations are consistent with the phenotypic and predicted BDNF-associated regulatory characteristics of synaptic cargo-containing microglia identified here. Importantly, intracellular synaptic material may reflect physiological remodeling, clearance of detached neuronal fragments, or removal of damaged synaptic components rather than elimination of intact functional synapses. The preservation of overall tissue SNAP25 and vGLut1/PSD95-defined excitatory synapse abundance in APP^SAA^ mice suggests that reduced microglial synaptic cargo is not simply attributable to diminished substrate availability. However, synapse abundance reflects the balance between formation, removal, and replacement, and unchanged bulk measurements cannot exclude alterations in synaptic turnover or function. Astrocytes may also compensate for changes in microglial synaptic remodeling [73]. Whether diminished microglial synaptic cargo compromises neuronal plasticity or the ability of neural circuits to adapt to changing physiological demands remains an important question.

The reduction in synaptic RNA-containing microglia across independent amyloid-containing models, but not tau-only models, suggests that different pathological stimuli may differentially influence microglial synaptic cargo handling. Similarly, Aβ exposure reduced synaptosome-associated fluorescence in adult primary microglia but not neonatal microglia or BV2 cells. These differences may reflect developmental functions, baseline uptake capacity, or culture-dependent phenotypic characteristics, underscoring the importance of cellular context when modeling microglial responses [74, 75]. Notably, reductions in synaptic RNA-containing microglia were also observed during natural aging and following VCD-induced ovarian failure. Although we detected no significant sex differences in the APPSAA cohort, these observations suggest that reproductive hormonal status may influence microglial synaptic interactions independently of biological sex. The reduction observed during natural aging further raises the possibility that diminished physiological synaptic remodeling precedes and potentially contributes to vulnerability to neurodegenerative disease.

Altered substrate recognition, however, is only one mechanism capable of reducing intracellular cargo. At any given time, microglial cargo abundance reflects the combined effects of acquisition, trafficking, degradation, and release. Our protein and RNA measurements quantify intracellular material, whereas CypHer5E fluorescence additionally depends on delivery to acidic compartments. Reduced fluorescence could therefore reflect diminished internalization or altered vesicular acidification, and localization of SNAP25 within CD68-positive compartments does not establish degradative flux. Distinct substrates may also impose different demands on lysosomal processing. Whereas Aβ fibrils require degradation of aggregated peptides, synaptic cargo contains complex protein- and lipid-rich membranes requiring coordinated activity of multiple lysosomal enzymes. Previous studies have demonstrated inefficient fibrillar Aβ degradation resulting from inadequate lysosomal acidification [76, 77] while disease-associated alterations in lipid metabolism and cholesterol handling may further influence substrate processing [78–80]. Particularly relevant is recent evidence that slowly degraded neuron-derived proteins accumulate within microglia during aging [81]. Although seemingly contrasting with our aging observations, intracellular RNA and protein abundance reflect distinct aspects of cargo acquisition and persistence. Reduced physiological synaptic cargo acquisition could therefore coexist with increased accumulation of damaged or degradation-resistant neuronal proteins.

A key contribution of this study is the development of SNAP-SHOT to integrate cargo-associated RNA signatures with intrinsic microglial transcriptional profiles. Previous studies have demonstrated that RNA derived from internalized cellular material can persist within phagocytes [16, 54, 55]. Our orthogonal protein-level findings support the interpretation of synaptic transcripts as cargo-associated signatures rather than an endogenous neuronal transcriptional program within microglia. Accordingly, enrichment of neuronal pathways, including synaptogenesis and SNARE-mediated vesicular transport, likely reflects cargo composition rather than intrinsic microglial activity. More broadly, SNAP-SHOT provides a framework for investigating relationships between cellular phenotype and interactions with the surrounding microenvironment using existing whole-cell transcriptomic datasets.

Several limitations warrant consideration. Although our complementary approaches consistently demonstrate reduced synaptic cargo, they do not distinguish the relative contributions of substrate acquisition, trafficking, acidification, and degradation. Direct measurements of cargo acquisition and turnover will be necessary to resolve these mechanisms. Although the consistency of our findings across independent datasets supports their generalizability, differences in animal age, disease stage, genetic background, tissue processing, and sequencing methodology may influence the detection and relative abundance of cargo-associated microglial populations. Furthermore, associations between synaptic cargo and microglial phenotype do not establish causality, and technical contributions to cargo-associated RNA signatures cannot be entirely excluded. The temporal progression and functional consequences of diminished synaptic cargo also remain unresolved. Notably, recent spatial proteomic analyses of human AD tissue identified reduced PSD95 and P2RY12 alongside increased pathological protein accumulation within highly reactive hippocampal CA1 microglia [82], providing convergent evidence for an association between microglial reactivity and diminished synaptic cargo. Nevertheless, direct validation of our findings in human tissue remains necessary.

These findings have important implications for therapeutic strategies targeting microglial function. Broad inhibition of microglial phagocytosis could inadvertently compromise physiological synaptic remodeling, whereas indiscriminate stimulation could exacerbate pathological synaptic elimination. An alternative therapeutic objective may be to selectively limit inappropriate synapse targeting while restoring physiological substrate recognition and processing. Establishing whether restoration of homeostatic microglia-synapse interactions improves neuronal plasticity and cognition will be essential. More broadly, our findings challenge the prevailing emphasis on the acquisition of detrimental immune functions and highlight the loss of physiological immune functions as a potentially fundamental mechanism of aging and neurodegenerative disease.

## METHODS

### KEY RESOURCES TABLE

| REAGENT or RESOURCE | SOURCE | IDENTIFIER |
|---|---|---|
| Antibodies |  |  |
| Rat anti-CD68 (FA-11) | Bio-Rad | Cat#MCA1957T; RRID:AB_2074849 |
| Rabbit polyclonal anti-PSD-95 | Invitrogen | Cat#51-6900; RRID:AB_2533914 |
| Guinea pig polyclonal anti-vGlut1 | MilliporeSigma | Cat#AB5905; RRID:AB_2301751 |
| Donkey anti-rabbit IgG, Alexa Fluor 488 | Jackson ImmunoResearch | Cat#711-545-152; RRID:AB_2313584 |
| Donkey anti-rat IgG, Alexa Fluor 488 | Jackson ImmunoResearch | Cat#712-545-153; RRID:AB_2340684 |
| Donkey anti-rabbit IgG, Alexa Fluor 647 | Jackson ImmunoResearch | Cat#711-605-152; RRID:AB_2492288 |
| Anti-SNAP25, Alexa Fluor 594 | BioLegend | Cat#836310; RRID:AB_2750110 |
| Rabbit anti-IBA1 | VWR | Cat#77973-870 |
| Anti-guinea pig IgG, Alexa Fluor 594 | Jackson ImmunoResearch | Cat#706-585-148; RRID:AB_2340474 |
| Anti-rat IgG, Alexa Fluor 647 | Abcam | Cat#ab150155; RRID:AB_2813835 |
| Anti-CD45, BUV805 | BD Biosciences | Cat#568336; RRID:AB_3684191 |
| Anti-CD11b, VioGreen | Miltenyi Biotec | Cat#130-113-811; RRID:AB_2726328 |
| Anti-CD317, BV650 | BioLegend | Cat#127019; RRID:AB_2562477 |
| Anti-P2RY12, PE | BioLegend | Cat#848004; RRID:AB_2721645 |
| Anti-SNAP25, Alexa Fluor 647 | BioLegend | Cat#836311; RRID:AB_2820135 |
| Anti-ACSA-2, PE-Vio770 | Miltenyi Biotec | Cat#130-116-246; RRID:AB_2727424 |
| Anti-CLEC7A (Dectin-1), APC | Miltenyi Biotec | Cat#130-139-276; RRID:AB_3757910 |
| Anti-CD63, APC-Vio770 | BioLegend | Cat#143924; RRID:AB_2860699 |
| IgG1 isotype control, Alexa Fluor 594 | BioLegend | Cat#400174; RRID:AB_3096998 |
| IgG1 isotype control, Alexa Fluor 647 | BioLegend | Cat#400130; RRID:AB_2800436 |
| Anti-P2RY12, BV421 | BioLegend | Cat#848027; RRID:AB_3717217 |
| Anti-CD11b, BV650 | BioLegend | Cat#101259; RRID:AB_2566568 |
| Anti-CD45, BV785 | BioLegend | Cat#103149; RRID:AB_2564590 |
| Anti-Dectin-1, PE | Miltenyi Biotec | Cat#130-102-987; RRID:AB_2651541 |
| Anti-Aβ (6E10) | BioLegend | Cat#803001; RRID:AB_2564653 |
| StarBright Blue 700 Goat Anti-Mouse IgG | Bio-Rad | Cat#12004159; RRID:AB_2884948 |
| Chemicals, peptides, and recombinant proteins |  |  |
| DAPI | Fisher Scientific | Cat#EN62248 |
| X-34 | Sigma-Aldrich | Cat#SML1954 |
| SYTOX Green | Fisher Scientific | Cat#S7020 |
| Zombie UV viability dye | BioLegend | Cat#423107 |
| Methoxy-X04 | Tocris | Cat#4920 |
| BODIPY | Thermo Fisher Scientific | Cat#3922 |
| HiLyte Fluor 488-labeled Aβ1-42 | AnaSpec | Cat#AS-60479-01 |
| CypHer5E | GE Life Sciences | Cat#PA15401 |
| Actinomycin D | Sigma-Aldrich | Cat#A1410-5MG |
| Triptolide | Sigma-Aldrich | Cat#T3652-1MG |
| Anisomycin | Sigma-Aldrich | Cat#A9789-25MG |
| Cytochalasin D | Tocris (Bio-Techne) | Cat#1233 |
| Wortmannin | Tocris | Cat#1232 |
| Pitstop 2 | Abcam | Cat#ab120687 |
| Dynasore | Tocris | Cat#2897 |
| Bafilomycin A1 | Tocris | Cat#1334 |
| Normal donkey serum | Abcam | Cat#ab7475 |
| Triton X-100 | VWR | Cat#97062-208 |
| EDTA-free protease inhibitor | Sigma-Aldrich | Cat#11836170001 |
| Phosphatase inhibitor | Thermo Fisher Scientific | Cat#A32957 |
| DNase I | Sigma-Aldrich | Cat#D4513 |
| Trypsin (2.5%) | Fisher Scientific | Cat#15090046 |
| Fetal bovine serum | Fisher Scientific | Cat#16140071 |
| Poly-D-lysine | Gibco | Cat#A38904-01 |
| GlutaMAX | Gibco | Cat#35050061 |
| Recombinant M-CSF | PeproTech | Cat#315-02 |
| Recombinant GM-CSF | PeproTech | Cat#315-03 |
| Trypan blue | Gibco | Cat#15250-061 |
| EveryBlot Blocking Buffer | Bio-Rad | Cat#12010020 |
| ProLong Gold Antifade Mounting Solution | Fisher Scientific | Cat#P36930 |
| Brain section storage solution | FD Neurotechnologies | Cat#PC101 |
| Fc receptor blocking reagent | BioLegend | Cat#156604 |
| Cell staining buffer | BioLegend | Cat#420204 |
| DMEM | Gibco | Cat#11320-033 |
| PBS | Gibco | Cat#21-040-CV |
| D-PBS | Gibco | Cat#14287-072 |
| HBSS | Gibco | Cat#14175-079 |
| Trypsin (0.25%) | Thermo Fisher Scientific | Cat#MT25050CI |
| Fixation reagent (flow cytometry) | Invitrogen | Cat#2988966 |
| Permeabilization reagent (flow cytometry) | Invitrogen | Cat#3431792 |
| Debris Removal Solution | Miltenyi Biotec | Cat#130-107-677 |
| Red blood cell lysis reagent | Miltenyi Biotec | Cat#130-107-677 |
| High Sensitivity D1000 ScreenTape | Agilent Technologies | Cat#5067-5584 |
| Syn-PER Synaptic Protein Extraction Reagent | Thermo Fisher Scientific | Cat#87793 |
| Trans-Blot Turbo RTA Transfer Kit | Bio-Rad | Cat#1704273 |
| 4-20% precast polyacrylamide gel | Bio-Rad | Cat#5671094 |
| LDS sample buffer | Invitrogen | Cat#2538212 |
| SDS running buffer | Invitrogen | Cat#NP0001 |
| 4-vinylcyclohexene diepoxide | Sigma-Aldrich | Cat#94956 |
| Equine chorionic gonadotropin | MedChemExpress | Cat#HY-N12634 |
| Human chorionic gonadotropin | Sigma-Aldrich | Cat#C1063 |
| Critical commercial assays |  |  |
| Adult Brain Dissociation Kit | Miltenyi Biotec | Cat#130-107-677 |
| Chromium Next GEM Single Cell Fixed RNA Sample Preparation Kit | 10x Genomics | Cat#1000414 |
| Chromium Fixed RNA Kit, Mouse Transcriptome | 10x Genomics | Cat#1000497 |
| Chromium Next GEM Chip Q Single Cell Kit | 10x Genomics | Cat#1000418 |
| Deposited data |  |  |
| scRNA-seq data | NCBI GEO | Available upon publication |
| SNAP-SHOT analysis scripts | Github | Available upon publication |
| SNAP-SHOT streamlined pipeline | Github | Available upon publication |
| SNAP-SHOT interactive Shiny application | Shinyapp | https://snapshot.ocanas.omrf.org/ |
| Experimental models: Cell lines |  |  |
| Mouse: BV2 microglial cell line | Laboratory of Willard M. Freeman (OMRF) | N/A |
| Mouse: L929 (source of conditioned medium) | Laboratory of Iker Etchegaray (OMRF) | N/A |
| Experimental models: Organisms/strains |  |  |
| Mouse: APP SAA: B6.Cg-App^tm1.1Dnli/J (homozygous) | The Jackson Laboratory | JAX:034711; RRID:IMSR_JAX:034711 |
| Mouse: APP WT: C57BL/6J | The Jackson Laboratory | JAX:000664; RRID:IMSR_JAX:000664 |
| Software and algorithms |  |  |
| Cell Ranger v9.0.0 | 10x Genomics | RRID:SCR_017344 |
| Python v3.10.2 | Python Software Foundation | RRID:SCR_008394 |
| CellBender v0.3.2 | Fleming et al. [84] | RRID:SCR_025990 |
| R v4.2.2 | R Foundation / Posit | RRID:SCR_001905 |
| Seurat | Satija Lab | RRID:SCR_016341 |
| scDblFinder | Bioconductor | RRID:SCR_022700 |
| Monocle 3 | Trapnell Lab | RRID:SCR_018685 |
| SeuratWrappers | Satija Lab | RRID:SCR_022555 |
| Harmony | Broad Institute | RRID:SCR_022206 |
| Ingenuity Pathway Analysis (IPA) | QIAGEN | RRID:SCR_008653 |
| GraphPad Prism v11 | GraphPad Software | RRID:SCR_002798 |
| Imaris v11 | Bitplane / Oxford Instruments | RRID:SCR_007370 |
| FlowJo v10.10.2 | BD Biosciences | RRID:SCR_008520 |
| Bash | GNU Project | RRID:SCR_021268 |
| BioRender | BioRender | RRID:SCR_018361 |
| Other |  |  |
| gentleMACS C-tubes | Miltenyi Biotec | Cat#130-093-237 |
| gentleMACS Octo Dissociator | Miltenyi Biotec | Cat#130-095-937 |
| 35 µm filter | Fisher Scientific | Cat#352235 |
| 4150 TapeStation analyzer | Agilent Technologies | Cat#G2992AA; RRID:SCR_019393 |
| Cell counting chamber slides | Fisher Scientific | Cat#C10228; RRID:SCR_019815 |
| 24-well cell culture plates | Greiner Bio-One | Cat#662160 |
| Trans-Blot Turbo Transfer System | Bio-Rad | Cat#1704150; RRID:SCR_023156 |
| ChemiDoc MP Imaging System | Bio-Rad | Cat#12003154; RRID:SCR_019037 |
| MACSQuant 10 flow cytometer | Miltenyi Biotec | Cat#130-196-434; RRID:SCR_020268 |
| Chromium Controller | 10x Genomics | RRID:SCR_019326 |
| NovaSeq 6000 | Illumina | RRID:SCR_016387 |
| Leica VT1000 S vibratome | Leica Microsystems | RRID:SCR_016495 |
| LSM 880 confocal microscope with Airyscan | ZEISS | RRID:SCR_020925 |
| Aurora spectral flow cytometer | Cytek Biosciences | RRID:SCR_019826 |

## EXPERIMENTAL MODEL AND STUDY PARTICIPANT DETAILS

All animal procedures were approved by the Institutional Animal Care and Use Committee (IACUC) at the Oklahoma Medical Research Foundation (OMRF) and performed in accordance with the National Institutes of Health (NIH) Guide for the Care and Use of Laboratory Animals. All mice were housed at the Oklahoma Medical Research Foundation and maintained at 22 ± 0.5 °C on a 14/10-h light/dark cycle. Male and female APP^SAA/SAA^ (B6.Cg-Apptm1.1Dnli/J, homozygous) mice were obtained from Jackson Laboratory (JAX:034711) and mated to generate APP^SAA/SAA^ (APP^SAA^). Male and female C57BL/6J (APP^WT^) mice were obtained from Jackson Laboratory (JAX:000664) to generate wildtype controls. ERα-KO mice used in the present study were from the same experimental cohort described previously [83]. Brain tissues were generously donated by Dr. Michael B. Stout.

## METHOD DETAILS

### Animal and tissue collection and dissociation for scRNA-seq

At 11-13 months of age (n=8-16), mice were euthanized via cervical dislocation followed by rapid decapitation, in line with the AVMA Guidelines for the Euthanasia of Animals. The hippocampus and cortex tissues were rinsed in Dulbecco’s Phosphate Buffered Saline (D-PBS; Gibco, 14287-072), minced, and placed into gentleMACS C-tubes (Miltenyi Biotec, 130-093-237), and processed to create a single-cell suspension using the Adult Brain Dissociation Kit (Miltenyi Biotec, 130-107-677) supplemented with Actinomycin D (Sigma-Aldrich, A1410), Triptolide (Sigma-Aldrich, T3652), and Anisomycin (Sigma-Aldrich, A9789) and homogenized on the gentleMACS Octo Dissociator System (Miltenyi Biotec, 130-095-937), as previously described [63]. Following debris removal (Miltenyi Biotec, 130-107-677), cells were resuspended in 1 mL of 0.5% BSA (Miltenyi Biotec, 130-091-376) in D-PBS and filtered through a 35 µm filter (Fisher Scientific, 352235).

### 4-Vinylcyclohexene dioxide (VCD) treatment and confirmation of estropause

Mice used to investigate the effects of reproductive aging were derived from a previously described experimental cohort [83]. At 3 months of age, female WT and ERα-KO mice received daily intraperitoneal injections of vehicle (50 µL sesame oil) or 4-vinylcyclohexene diepoxide (VCD; Sigma-Aldrich, 94956; 160 mg/kg dissolved in sesame oil) for 15 consecutive days. Eighty days after completion of treatment, mice received an intraperitoneal injection of equine chorionic gonadotropin (eCG; 5 IU; MedChemExpress, HY-N12634), followed by human chorionic gonadotropin (hCG; 5 IU; Sigma-Aldrich, C1063) 48 h later to assess ovarian responsiveness to gonadotropin stimulation. VCD-induced ovarian failure was confirmed by persistent anestrus assessed through vaginal cytology, elevated circulating follicle-stimulating hormone concentrations, and reduced ovarian size. Cortical and hippocampal tissues were collected at 9 months of age for downstream analyses.

### Single-cell RNA sequencing library preparation

Single-cell RNA sequencing (scRNA-seq) libraries were prepared using the Chromium Fixed RNA Profiling workflow (10x Genomics, CG000527) according to the manufacturer’s instructions. Following tissue dissociation, cells were counted using a MACSQuant 10 flow cytometer and fixed using the Chromium Next GEM Single Cell Fixed RNA Sample Preparation Kit (10x Genomics, 1000414).

Fixed cells were processed using the Chromium Fixed RNA Kit, Mouse Transcriptome (10x Genomics, 1000497). Mouse whole-transcriptome probe pairs containing sample-specific barcodes were hybridized to RNA within individual fixed samples to enable multiplexing. Following probe hybridization, samples were pooled and washed to remove unbound probes. Pooled cells were counted and loaded to target the recovery of approximately 64,000 cells.

Gel beads-in-emulsion (GEMs) were generated using the Chromium Next GEM Chip Q Single Cell Kit (10x Genomics, 1000418) on a Chromium Controller. During GEM processing, hybridized probe pairs were ligated and labeled with cell-specific barcodes and unique molecular identifiers (UMIs). Following GEM recovery and cleanup, barcoded products were amplified and used for gene-expression library construction according to the manufacturer’s instructions.

Final libraries were quantified by quantitative PCR, and fragment size distributions were assessed using High Sensitivity D1000 ScreenTape (Agilent Technologies, 5067-5584) on a 4150 TapeStation analyzer (Agilent Technologies, G2992AA). Libraries were sequenced on an Illumina NovaSeq 6000 using paired-end sequencing, generating approximately 900 million reads.

### scRNA-seq quality control and data analysis

Fastq files were generated and demultiplexed from raw base call (bcl) files using the Cellranger v9.0.0. Alignment, filtering, barcode counting and unique molecular identifier counting were conducted with the cellranger multi pipeline using the refdata-gex-GRCm39-2024-A (probe set: Chromium_Mouse_Transcriptome_Probe_Set_v1.1.1_GRCm39-2024-A). reference transcriptome with default settings. The resultant raw count matrices were processed on a Linux-based high-performance computing (HPC) cluster using a Bash script that loaded Python (v3.10.2) and CellBender (v0.3.2). CellBender was used to estimate and remove ambient RNA contamination from each sample [84]. The corrected count matrices were loaded into R Studio (Rv4.2.2) and converted into Seurat objects using the Seurat package [85].

Low-quality cells were filtered by retaining cells with >500 counts, <6,000 features, and <10% mitochondrial transcripts. Doublets were identified and removed using the scDblFinder package [86]. Quality-controlled Seurat objects were subsequently merged into a single Seurat object for downstream analyses. The merged dataset was normalized, highly variable genes were identified, the data were scaled, and principal component analysis (PCA) was performed using Seurat. The number of principal components used for downstream analyses was determined by inspection of elbow plots. Uniform Manifold Approximation and Projection (UMAP) was used for dimensionality reduction and visualization. Samples were co-projected onto a shared UMAP to evaluate potential batch effects, and because no substantial batch effects were observed, additional data integration was not performed. Sample-level proportions were subsequently grouped by pathological condition (APP^WT^ and APP^SAA^), with samples containing additional treatments or mutations excluded from statistical analysis (**Extended Data Table 1**). Differentially expressed gene (DEG) analyses between clusters and experimental groups were performed using Seurat and uploaded to Ingenuity Pathway Analysis (IPA; Qiagen) to assess the biological significance. Module scores were calculated using Seurat’s AddModuleScore function as the average expression of each predefined gene set. Statistical analyses and graph generation were performed using GraphPad Prism v11 (GraphPad Software).

For trajectory analysis, the microglial subset from the integrated Seurat object was converted to a Monocle 3 cell data set using the SeuratWrappers package. The UMAP embedding generated in Seurat was transferred to Monocle 3 for trajectory inference. Pseudotime was calculated with the root node defined by the predominant principal graph node corresponding to homeostatic microglia. Principal graph nodes were subsequently classified into three biological trajectory states (Homeostatic, IRM, and DAM) according to the predominant canonical microglial populations associated with each node. Individual cells were then assigned a trajectory state according to their nearest principal graph node.

### SNAP-SHOT: identification and characterization of cargo-associated microglial transcriptomes

We developed SNAP-SHOT (Synaptic Neuronal RNA Assessment in Phagocytosis via Single-cell High-throughput Omics Technology), an analytical framework for identifying microglial populations enriched for cargo-associated RNA signatures in whole-cell scRNA-seq datasets. SNAP-SHOT builds on previous observations that RNA derived from internalized cellular material can be detected within the transcriptomes of phagocytic cells [15, 16].

Following ambient RNA correction and doublet removal, microglia were identified from the broader CNS cell population using established lineage markers and subsetted for independent transcriptional analysis. Unsupervised clustering was performed without requiring a priori selection of microglial activation states or classification based on the expression of individual synaptic genes. Microglial clusters were subsequently annotated using differentially expressed marker genes, including both established microglial phenotypic markers and non-microglial transcripts.

Populations exhibiting coordinated enrichment of neuronal or astrocytic transcripts were designated according to their predominant cargo-associated RNA signatures. In the primary dataset, microglia enriched for neuronal transcripts, including *Snap25*, *Dlg4*, and *Nrgn*, were designated *Snap25*-containing microglia, whereas microglia enriched for astrocytic transcripts, including *Slc1a2*, *Sparcl1*, and *Aldoc*, were designated *Slc1a2*-containing microglia. These designations describe RNA signatures associated with microglial transcriptional profiles rather than distinct cellular lineages.

To infer the composition of neuronal RNA associated with individual microglial populations, module scores were calculated using predefined pan-synaptic, excitatory synaptic, inhibitory synaptic, and neuronal soma-associated gene signatures [59, 60]. Module scores were generated using Seurat’s AddModuleScore function, which calculates the average expression of genes within a specified gene set relative to expression-matched control genes.

To investigate the relationship between cargo-associated RNA signatures and microglial transcriptional identity, differential gene expression, pathway enrichment, upstream regulator, marker-gene overlap, and trajectory analyses were performed as described below. The relative abundance of each microglial cluster was calculated independently for each biological sample as the number of cells assigned to that cluster divided by the total number of microglia recovered from the corresponding sample.

SNAP-SHOT uses coordinated RNA signatures as proxies for cellular cargo and does not directly establish the intracellular localization, route of acquisition, or degradation of individual transcripts. Accordingly, transcriptomic findings were interpreted alongside independent protein-level measurements obtained using FEAST and three-dimensional confocal imaging. A GitHub page with these details will be released upon peer-reviewed publication.

### Differential gene expression and pathway analysis

Differential gene expression analyses were performed using Seurat to identify transcriptional signatures distinguishing *Snap25*-containing microglia from other microglial populations. Comparisons were performed against homeostatic microglia, disease-associated microglia (DAM), interferon-response microglia (IRM), and all other microglial populations combined.

For pathway analysis, differentially expressed genes meeting an adjusted P-value threshold of 0.05 were analyzed using Ingenuity Pathway Analysis (IPA; QIAGEN). Canonical pathway and upstream regulator analyses were performed to identify biological pathways and candidate regulators associated with synaptic cargo-containing microglia. IPA activation z-scores were used to infer the predicted direction of pathway and upstream regulator activity, with positive and negative z-scores indicating predicted activation and inhibition, respectively.

Because Snap25-containing microglial transcriptomes include both microglial and putative cargo-associated transcripts, enrichment of neuronal pathways was interpreted as potentially reflecting cargo composition rather than intrinsic microglial pathway activity.

Overlapping marker genes among microglial populations were visualized using UpSet plots. Expression of selected genes involved in phosphatidylserine recognition, TAM receptor signaling, engulfment machinery, TREM2-associated signaling, complement recognition and regulation, and integrin-mediated interactions was visualized using dot plots.

### Microglial trajectory analysis

Microglial trajectories were inferred using Monocle 3. The microglial Seurat object was converted to a Monocle 3 cell data set using SeuratWrappers, and the UMAP embedding generated in Seurat was retained for trajectory inference. Pseudotime was calculated using a root node selected within the principal graph region predominantly occupied by homeostatic microglia. Principal graph nodes were subsequently classified into three trajectory states (State 1, homeostatic; State 2, IRM; State 3, DAM) according to the predominant canonical microglial populations associated with each node. Individual cells were assigned to trajectory states based on their nearest principal graph node, and the distribution of each transcriptionally defined microglial population across the three trajectory states was calculated. This analysis was used to infer transcriptional relationships between microglial populations rather than establish experimentally validated lineage transitions or temporal progression.

### Immunofluorescence staining

Mice were deeply anesthetized with isoflurane and transcardially perfused with D-PBS. Brains were harvested, hemisected, and immersion-fixed in 4% paraformaldehyde (PFA) for 4 hr. Following fixation, tissues were transferred to phosphate-buffered saline (PBS; Gibco, 21-040-CV) and maintained at 4 °C until sectioning. Sagittal sections (100 µm) were generated using a Leica VT1000 S vibratome and stored in tissue storage solution (FD NeuroTechnologies, PC101) at −20 °C until staining.

Free-floating sections were washed five times in PBS to remove residual storage solution. For experiments involving amyloid plaque visualization, fibrillar amyloid deposits were labeled before antibody staining by incubating sections in 10 µM X-34 (Sigma-Aldrich, SML1954) prepared in 40% ethanol and adjusted to pH 10 using NaOH for 20 min at room temperature (RT), followed by three washes in PBS.

Sections were blocked for 1 h at RT in PBS containing 10% normal donkey serum (NDS; Abcam, ab7475) and 0.3% Triton X-100 (VWR, 97062-208). Primary and secondary antibodies were diluted in PBS containing 5% NDS and 0.3% Triton X-100. Sections were incubated with primary antibodies overnight at 4 °C, washed twice in PBS for 30 min, and incubated with species-appropriate fluorophore-conjugated secondary antibodies for 2 h at RT. Antibody information is provided in **Extended Data Table 2**.

Following secondary antibody incubation, sections were washed twice in PBS and counterstained with DAPI (Fisher Scientific, EN62248) or SYTOX Green (Fisher Scientific, S7020), where indicated. Sections were mounted onto glass slides using ProLong Gold Antifade Mountant (Fisher Scientific, P36930), coverslipped, allowed to cure for 24 h, and sealed before imaging.

### Confocal image acquisition and analysis

Fluorescent images were acquired using a Zeiss LSM 880 laser-scanning confocal microscope equipped with Airyscan detection. Identical laser power, detector gain, pinhole size, and image acquisition settings were maintained for all samples within each experiment. Z-stack images spanning the entire tissue thickness were collected using either a 40x water-immersion objective or a 63x oil-immersion objective, as indicated.

Image stacks were imported into Imaris v11 (Bitplane, Oxford Instruments) for three-dimensional reconstruction and quantitative image analysis. Specific surfaces were generated using identical segmentation parameters across all samples within each experiment. These parameters were saved as Imaris workflow files and applied uniformly to all experimental groups to ensure consistent image segmentation and quantification.

Briefly, excitatory synapses were identified by colocalization of PSD95 and vGlut1 surfaces, with the distance of 0.5 µm or less, and synaptic density was quantified by measuring the density of colocalized puncta. IBA1 surfaces were used to quantify microglia, intracellular puncta, and colocalization with synaptic proteins. For analyses of synaptic engulfment, SNAP25 puncta, volume, and colocalization with IBA1^+^ microglia were quantified using Imaris masking and colocalization tools. Amyloid plaques were reconstructed from X-34 fluorescence, and plaque-associated microglia were identified based on their spatial proximity to plaque surfaces. Quantitative measurements, including marker volume, colocalization, intracellular cargo volume, and cell-to-plaque spatial relationships, were obtained using Imaris measurement and distance transformation tools. Statistical analyses and graph generation were performed using GraphPad Prism v11.

### Flow cytometry

Flow cytometry was performed as previously described [54, 87]. To label amyloid plaques *in vivo*, mice received an intraperitoneal injection of Methoxy-X04 (10 mg/kg) 16-24 h before tissue collection. Mice were deeply anesthetized and transcardially perfused with D-PBS. The cortex and hippocampus were rapidly dissected on ice and processed separately. To minimize *ex vivo* phagocytosis, tissue was incubated with a phagocytosis inhibitor cocktail (**Extended Data Table 2**) prior to and during enzymatic dissociation using the Adult Brain Dissociation Kit (Miltenyi Biotec) on a gentleMACS Octo Dissociator.

Transcriptional and translational inhibitors (**Extended Data Table 2**) were also included during tissue dissociation to minimize *ex vivo* transcriptional artifacts. Cell suspensions were filtered through a 70-μm cell strainer, subjected to myelin and debris removal, and resuspended in staining buffer.

Cells were first stained with viability dye, followed by Fc receptor blockade (BioLegend, 156604) and surface staining using fluorophore-conjugated antibodies (**Extended Data Table 2**). Neutral lipids were labeled, after which cells were fixed (Invitrogen, 2988966), permeabilized (Invitrogen, 3431792), and stained intracellularly. Appropriate unstained, single-stained, and isotype controls were included for spectral unmixing and gating. Samples were acquired on a Cytek Aurora spectral flow cytometer (Cytek Biosciences), and data were analyzed using FlowJo software v10.10.2 (BD Biosciences). Debris, doublets, and dead cells were excluded prior to analysis, and microglia were identified as CD11b^high^CD45^mid^ cells. Statistical analyses and graph generation were performed using GraphPad Prism v11.

### Preparation of Aβ peptides and fibrils

HiLyte Fluor 488-conjugated amyloid-β1-42 (Aβ42; AnaSpec, AS-60479-01) was prepared and used as previously described [88]. Briefly, Aβ42 was resuspended in 10 μL of 10 nM NaOH and adjusted to a final concentration of 1 mg/mL by the addition of 90 μL PBS. Aβ42 peptide was used following resuspension, whereas fibrillar Aβ42 was generated by incubating the resuspended peptide at 37 °C with agitation (2000 rpm) for 48 h. Aβ42 preparations were characterized by gel electrophoresis and immunoblotting, confirming predominantly low-molecular-weight Aβ species in the peptide preparation and high-molecular-weight assemblies in the fibrillar preparation (**Supplementary Fig. 1**).

### Western blot

Western blot was performed to validate the composition of Aβ42 as previously described [89]. Aβ42 peptide and fibril samples were diluted in LDS sample buffer (Invitrogen, 2538212) to load 200 pmol of Aβ42 per lane and separated on a 4-20% precast polyacrylamide gel (Bio-Rad, 5671094) at 100 V for 2 h in 1x SDS running buffer (Invitrogen, NP0001). Proteins were transferred to a PVDF membrane using the Trans-Blot Turbo RTA Transfer Kit (Bio-Rad, 1704273) and Trans-Blot Turbo Transfer System (Bio-Rad, 1704150) according to the manufacturer’s instructions. Following transfer, the membrane was blocked with EveryBlot Blocking Buffer (Bio-Rad, 12010020) for 5 min and incubated overnight at 4 °C with the 6E10 anti-Aβ primary antibody (1:3,000; BioLegend, 803001) diluted in blocking buffer. The following day, the membrane was washed five times for 5 min each with 1x Tris-buffered saline containing Tween-20 (TBS-T; Fisher Scientific, 28360) and incubated with anti-mouse secondary antibody (1:2,000; Bio-Rad, 12004159) for 1 h at RT. The membrane was subsequently washed six times for 5 min each with 1x TBS-T, and images were acquired using a ChemiDoc MP Imaging System (Bio-Rad, 12003154).

### Synaptosome preparation

Synaptosomes were isolated from adult wild-type mouse brains using Synaptic Protein Extraction Reagent (Thermo Fisher Scientific, 87793) supplemented with EDTA-free protease (Sigma-Aldrich, 11836170001) and phosphatase (Thermo Fisher Scientific, A32957) inhibitors, according to the manufacturer’s instructions and as previously described [90]. Briefly, brain tissues were homogenized in ice-cold Syn-PER reagent (10 mL/g tissue) using a Dounce homogenizer with 10 slow strokes. Homogenates were centrifuged at 1,200 x g for 10 min at 4 °C to remove cellular debris, followed by centrifugation of the collected supernatants at 15,000 x g for 20 min at 4 °C to pellet synaptosomes. Synaptosome pellets were resuspended in calcium- and magnesium-free Hanks Balanced Salt Solution (HBSS; Gibco, 14175-079) and maintained on ice until further use. Extracted synaptosomes were quantified using cell counting chamber slides (Fisher, C10228) following trypan blue staining (Gibco, 15250-061). Isolated synaptosomes were subsequently labeled with approximately 12 μM CypHer5E (GE Life Sciences, PA15401) and washed to remove unbound dye as previously described [91].

### Primary neonatal mixed glial culture

Primary mixed glial cultures were prepared from the cerebral cortices of postnatal day 4-5 (P4-5) APP^WT^ mouse pups as previously described [92, 93]. Briefly, cortices were isolated following removal of the meninges, mechanically dissociated, and enzymatically digested with DNase I (2000 Kunitz units/mL; Sigma Aldrich, D4513) and 2.5% trypsin (Fisher, 15090046). The enzymatic reaction was terminated with Dulbecco’s modified Eagle medium without sodium pyruvate (DMEM; Gibco, 11320-033) supplemented with 30% fetal bovine serum (FBS; Fisher, 16140071), and the tissue was gently triturated to generate a single-cell suspension. Cells were centrifuged, resuspended in microglia media consisting of DMEM supplemented with 10% FBS, 1% penicillin-streptomycin (Fisher, 15140122), and 1-2% L929-conditioned medium, and plated onto 24-well cell culture plates (Greiner Bio-One, 662160) coated with poly-D-lysine (Gibco, A38904-01). Cultures were maintained at 37 °C in a humidified incubator with 5% CO₂, and additional microglia media was added on day 4. On day 10, the microglial population within the mixed glial cultures was validated by flow cytometry based on CD11b and CD45 expression. On day 11, mixed glial cultures were used directly for downstream experiments without isolating microglia from the astrocytic monolayer.

### Primary adult mouse mixed glial culture

Primary adult glial cultures were established from the cortex and hippocampus of 7-12 mo adult APP^WT^ mice as previously described [94]. Briefly, brain tissue was mechanically minced and enzymatically dissociated using the Adult Brain Dissociation Kit (Miltenyi Biotec) on a gentleMACS Octo Dissociator according to the manufacturer’s instructions without any inhibitors. Following dissociation, cell suspensions were filtered through a 70-μm cell strainer, subjected to debris removal and red blood cell lysis (Miltenyi, 130-107-677), and resuspended in Adult Glial Medium (AGM) consisting of DMEM supplemented with 10% FBS, 1% penicillin-streptomycin, and 1% GlutaMAX (Gibco, 35050061). Immediately before use, AGM was supplemented with 100 ng/mL of recombinant macrophage colony-stimulating factor (M-CSF; PeproTech, 315-02) and 50 ng/mL of granulocyte-macrophage colony-stimulating factor (GM-CSF; PeproTech, 315-03). Cells were cultured in poly-D-lysine-coated 24-well cell culture plates at 37 °C in a humidified incubator with 5% CO₂. Half of the culture medium was replaced on day 5, followed by complete medium replacement on day 10 using freshly prepared cytokine-supplemented AGM. On day 13, the microglial population within the mixed glial cultures was validated by flow cytometry based on CD11b and CD45 expression. On day 14, cultures were harvested for downstream experiments after reaching appropriate confluency.

### BV2 microglial cell culture

BV2 immortalized microglial-like cells were maintained under standard culture conditions [95, 96] and subjected to the same Aβ and synaptosome exposure paradigm described below. Synaptosome-associated fluorescence was quantified by flow cytometry following exposure to pAβ or fAβ.

### In vitro synaptosomal cargo assay

Primary neonatal or adult glial or BV2 cultures were incubated with 0.5 μM HiLyte Fluor 488-labeled Aβ42 peptides or fibrils, CypHer5E-labeled synaptosomes at a 1:10 phagocyte-to-target ratio, or both simultaneously for 1 h at 37 °C. For the negative phagocytosis control, cells were pretreated with 1 μM cytochalasin D (Bio Techne, 1233/1) for 30 min to inhibit actin-dependent phagocytosis. Following pretreatment, the medium was removed, and cells were incubated with 1 μM cytochalasin D throughout the 1 h phagocytosis assay. Following treatment, cells were washed twice with ice-cold PBS and detached with 0.25% trypsin (Fisher, MT25050CI) for 5 min at 37 °C. Trypsinization was terminated by the addition of culture medium, and cells were collected for flow cytometric analysis.

Cells were washed with cell staining buffer (BioLegend, 420201) and incubated with Fc receptor blocking reagent for 5 min on ice before staining with fluorophore-conjugated antibodies (**Extended Data Table 2**) for 30 min at 4 °C protected from light. Unstained and single-stained controls were included for spectral unmixing and gating. Following staining, cells were washed and resuspended in cell staining buffer for acquisition on a Cytek Aurora spectral flow cytometer (Cytek Biosciences). Flow cytometry data were analyzed using FlowJo software (BD Biosciences). Following exclusion of debris and doublets, microglia were identified as CD11b⁺CD45⁺ cells. Uptake of Aβ42 and synaptosomes was quantified based on HiLyte Fluor 488 and CypHer5E fluorescence, respectively, within the microglial population.

### Integrated analysis of publicly available scRNA-seq datasets

Publicly available scRNA-seq datasets encompassing various mouse models of AD, aging, and other neurological conditions were obtained from the Gene Expression Omnibus (GEO) repository (**Extended Data Table 3**). Datasets were selected based on the availability of appropriate sample-level metadata. Individual datasets were converted into Seurat objects using the Seurat package, and sample metadata were created according to genotype, sex, age, mouse strain, pathological condition, and treatment. To apply consistent quality-control criteria across datasets, cells were retained if they contained >500 total transcript counts, <6,000 detected features, and <10% mitochondrial transcripts. Doublets were identified and removed using the scDblFinder package.

Following quality control, individual Seurat objects were normalized, highly variable genes were identified, data were scaled, and principal component analysis (PCA) was performed using Seurat. The number of principal components used for downstream analyses was determined by inspection of elbow plots. UMAP was used for dimensionality reduction and visualization. Microglia within each dataset were identified based on the expression of established microglial marker genes and merged into a single Seurat object, and batch effects across datasets were corrected using the Harmony package. The integrated microglial dataset was subsequently subjected to dimensionality reduction and unsupervised clustering, and microglial clusters were annotated according to established marker-gene expression.

To compare microglial composition across pathological conditions, the proportion of cells belonging to each microglial cluster was calculated independently for each biological sample relative to the total number of microglia within that sample. Sample-level proportions were subsequently grouped by pathological condition (WT, Aβ, tau, or Aβ + tau), with samples containing additional treatments or mutations excluded from statistical analysis (**Extended Data Tables 1 and 3**). To characterize neuronal material associated with individual microglial populations, module scores for predefined excitatory-associated synaptic, inhibitory-associated synaptic, and neuronal soma-associated gene signatures were calculated using the Seurat AddModuleScore function. For pathway analysis, DEGs between *Snap25*-containing microglia and all remaining microglial populations were identified using the Seurat FindMarkers function and analyzed using IPA. Statistical analyses and graph generation were performed using GraphPad Prism v11.

### Statistics

Statistical analyses were performed using GraphPad Prism v11 and R. Individual animals or independent biological cultures were considered biological replicates, and measurements from multiple cells, images, or tissue sections were aggregated at the biological replicate level before statistical comparisons. Paired or repeated-measures analyses were used where multiple measurements were obtained from the same biological replicate. Specific statistical tests, multiple-comparisons procedures, and sample sizes are indicated in the corresponding figure legends. Data are presented as mean ± SD unless otherwise indicated. Statistical significance was defined as P < 0.05.

## RESOURCE AVAILABILITY

### Lead contact

Further information and requests for resources and reagents should be directed to the lead contact, Sarah R. Ocañas.

### Materials availability

This study did not generate any new, unique reagents.

### Data and code availability

The datasets generated during the current study are available in a publicly accessible repository. Raw and processed data files are available in the NCBI Gene Expression Omnibus (GEO) repository, which will be made publicly available upon publication or request from authors. An interactive Shiny-based web application is also available at https://snapshot.ocanas.omrf.org/. Publicly available scRNA datasets were retrieved from NCBI Gene Expression Omnibus (**Extended Data Table 1**). The scRNA-seq data analysis was performed using scripts in R, which will be available through GitHub upon publication.

## ACKNOWLEDGEMENTS

This work was supported by funding from the National Institutes of Health (NIH; DP5OD033443 (S.R.O), P30AG050911 (S.R.O., W.M.F), R56AG067754 (W.M.F.), T32AG052363 (J.E.J.C.)), Alzheimer’s Association (SAGA23-1072406 (S.R.O)), BrightFocus Foundation (A2026024S (S.R.O.)), Presbyterian Health Foundation (S.R.O., W.M.F.), OMRF Rita Walker Discovery Fund for Alzheimer’s Disease Research (S.R.O., W.M.F.), OMRF Predoctoral Scholarship (S.K.), and the Department of Veterans Affairs, Veterans Health Administration, Office of Research and Development Biomedical Laboratory Research and Development Service MERIT award I01BX003906 (W.M.F.), Research Career Scientist award IK6BX006033 (W.M.F.). Fifty percent of this work was supported by federal grant funds and fifty percent by non-federal grants and institutional funds. Schematics were created using BioRender. We thank the core facilities at the Oklahoma Medical Research Foundation (OMRF), including the Clinical Genomics Core (CGC), Center for Biomedical Data Sciences (CBDS), Imaging Core, and Flow Cytometry Core, for their extensive technical support and assistance throughout this study.

## AUTHOR CONTRIBUTIONS

S.K. and S.R.O. conceptualized and led the study. J.I.E. provided critical scientific guidance and feedback throughout the study. S.K., P.S., and J.I.E. performed primary cell culture experiments, and S.K. analyzed the data. S.K., S.R., P.S., E.P., S.B., and T.R. performed *in vivo* flow cytometry experiments, and S.K. analyzed the data. S.K. and S.R. performed immunohistochemistry. S.K., A.K., and M.F. performed three-dimensional analysis of confocal images. S.K., S.R., E.P., J.E.J.C., and S.R.O. performed and analyzed in-house scRNA-seq experiments. S.R. curated and managed all the publicly available scRNA-seq datasets used in this study, and S.K. performed downstream analyses. S.R. and S.R.O. managed data and code access. S.R.J., R.S-M., and M.B.S. contributed to the estrogen depletion experiments and interpretation. A.S. maintained the mouse colony. W.K. and L.H. performed acute brain slice experiments under the guidance of M.J.B., and S.K. analyzed the data. W.M.F., M.J.B., H.C.R., and C.D.N. provided intellectual input and contributed to the interpretation of the findings. S.K. and S.R.O. wrote the original draft of the manuscript. All authors contributed to data interpretation and manuscript review and editing. All authors approved the final manuscript.

## DECLARATION OF GENERATIVE AI AND AI-ASSISTED TECHNOLOGIES IN THE MANUSCRIPT PREPARATION PROCESS

During the preparation of this work, the author(s) used ChatGPT (OpenAI) to improve the clarity, readability, and organization of the manuscript and to assist in identifying relevant literature. All AI-assisted content was critically reviewed, verified, and edited by authors, who take full responsibility for the content of the published article.

## SUPPLEMENTARY FIGURES

**Supplementary Fig. 1:**
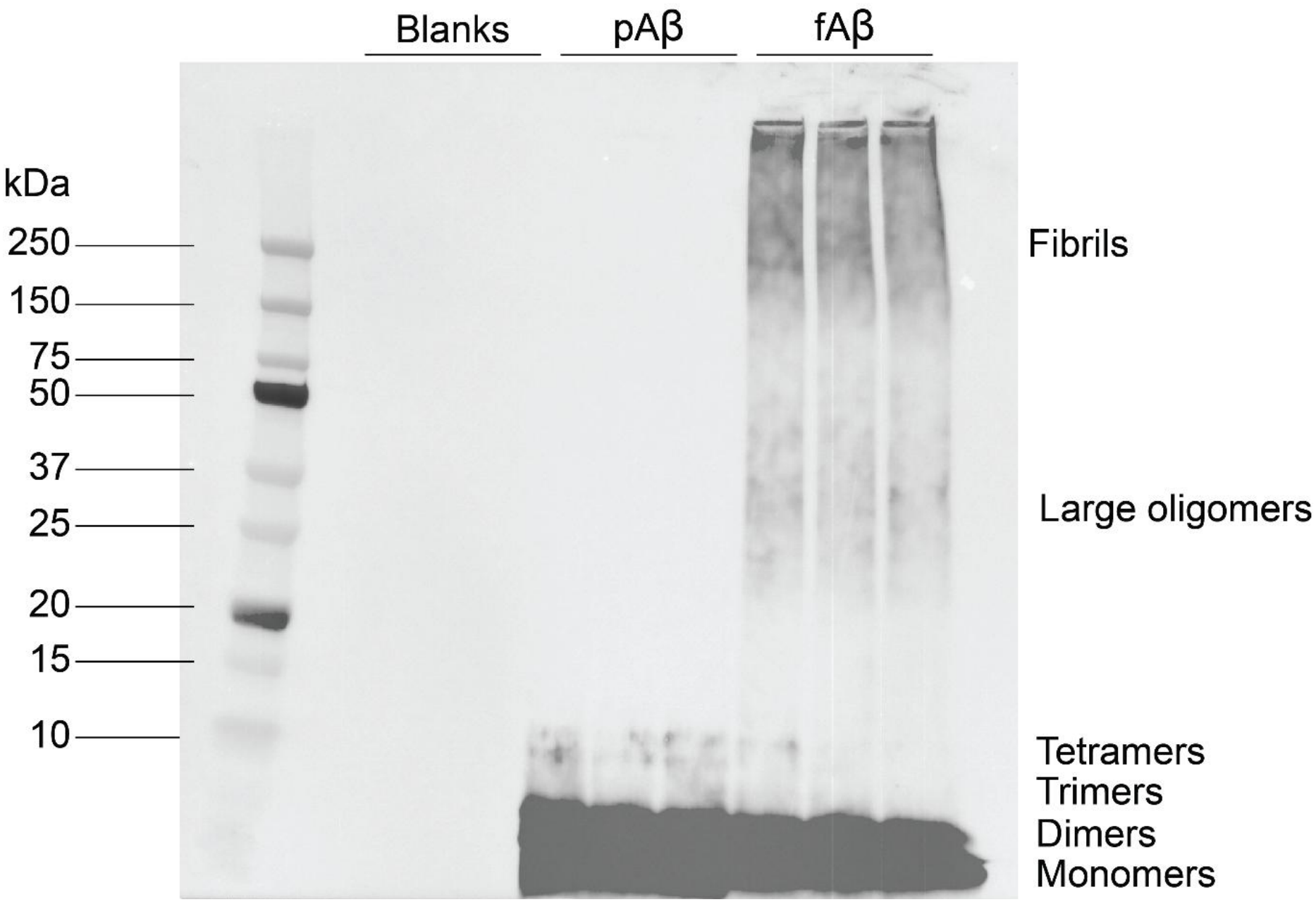
Characterization of Aβ peptide and fibril preparations. Validation of peptide Aβ (pAβ) and fibrillar Aβ (fAβ) preparations by Western blot, shown as composite image with molecular weight markers. Approximate positions of monomeric, dimeric, trimeric, tetrameric, larger oligomeric, and fibrillar Aβ species are indicated.

**Supplementary Fig. 2:**
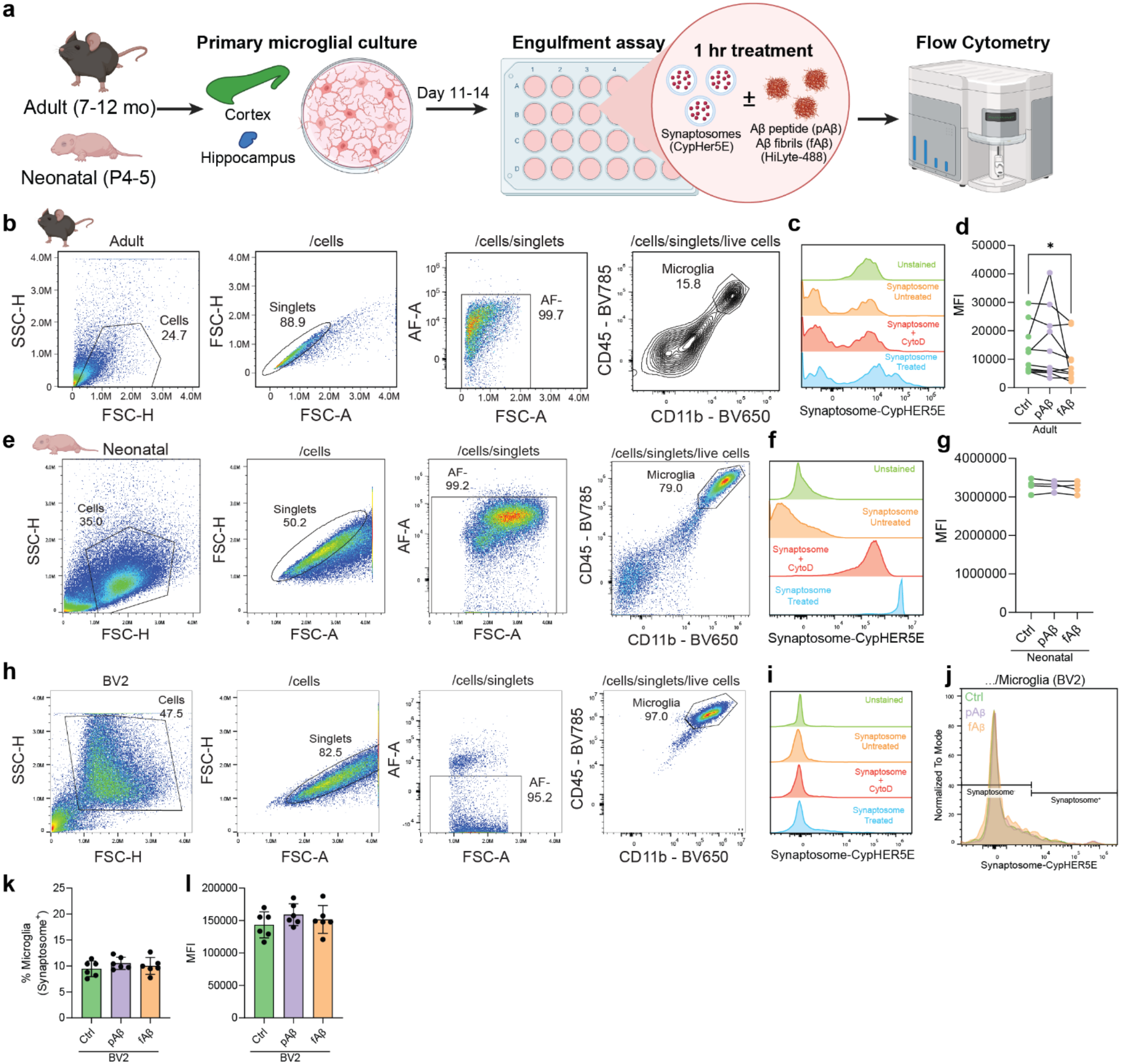
Validation and optimization of the *in vitro* synaptosome engulfment assay. **a,** Experimental workflow for assessing synaptosome engulfment by adult (7-12 months) and neonatal (postnatal day 4-5) primary microglia. **b,** Representative flow cytometry gating strategy for adult primary microglia, including sequential gating of cells, singlets, autofluorescence-negative (AF^−^) cells and CD11b⁺CD45^mid^ microglia. **c,** Representative offset histograms of CypHer5E fluorescence in unstained, synaptosome-untreated, synaptosome- and cytochalasin D (CytoD)-treated, and synaptosome-treated adult primary microglia. **d,** Quantification of CypHer5E mean fluorescence intensity (MFI) in adult primary microglia following control, amyloid-β peptide (pAβ) or fibril (fAβ) treatment. **e-g,** Representative gating strategy **(e),** offset fluorescence histograms **(f)** and quantification of CypHer5E MFI following Aβ exposure **(g)** in neonatal primary microglia. **h,i,** Representative gating strategy immortalized microglial culture **(h)** and offset fluorescence histograms **(i)** for BV2 cells. **j,** Representative overlaid histograms of CypHer5E fluorescence in control, pAβ-treated and fAβ-treated BV2 cells. **k,l,** Quantification of the percentage of CypHer5E⁺ BV2 cells **(k)** and CypHer5E MFI **(l)** following Aβ exposure. For **d,g,** each point represents an independent biological replicate from adult (n = 10) or neonatal (n = 4) cultures, with connecting lines indicating microglia derived from the same animal across treatment conditions. Statistical comparisons were performed using repeated-measures one-way ANOVA with Tukey’s multiple-comparisons test. Data in **k,l** were analyzed using one-way ANOVA with Tukey’s multiple-comparisons test. Bars represent mean ± SD. \**p* < 0.05.

**Supplementary Fig. 3:**
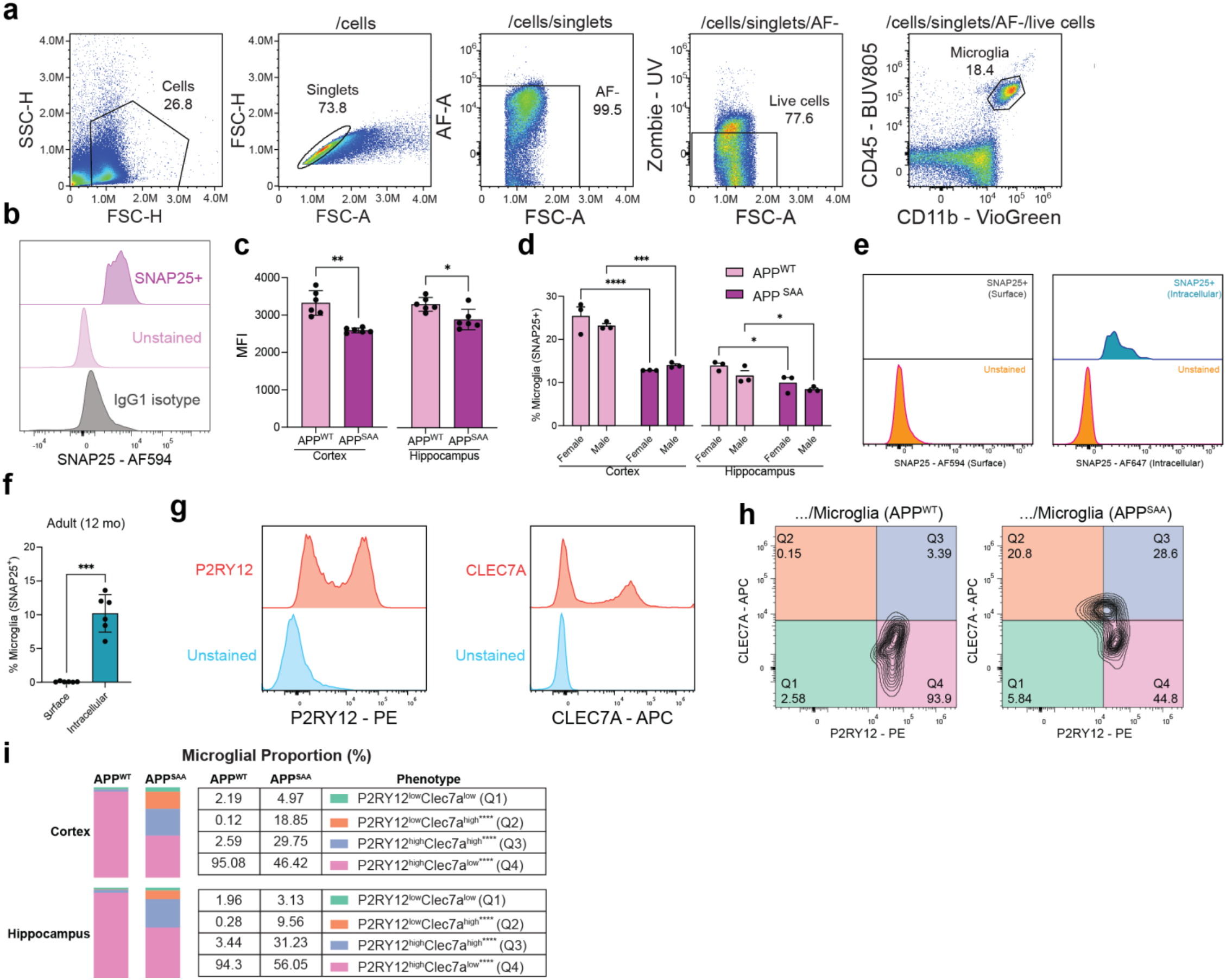
Characterization of SNAP25-containing microglia and microglial phenotypic changes in APP^SAA^ mice. **a,** Representative flow cytometry gating strategy used to identify microglia (CD11b^+^CD45^mid^) following sequential filtering on cells, singlets, auto-fluorescent-negative (AF-), and live cells. **b,** Representative offset histograms showing intracellular SNAP25 staining, unstained control, and IgG1 isotype control used to establish SNAP25 detection by flow cytometry. **c,** SNAP25 mean fluorescence intensity (MFI) in cortical and hippocampal microglia from female and male APP^WT^ and APP^SAA^ mice. **d,** Proportion of SNAP25-positive microglia in the cortex and hippocampus of female and male APP^WT^ and APP^SAA^ mice. **e,** Representative offset histograms comparing surface and intracellular SNAP25 staining with corresponding unstained controls. **f,** Proportion of microglia positive for SNAP25 following surface or intracellular staining in adult (12 mo) APP^WT^ mice. **g,** Representative offset histograms showing P2RY12 and CLEC7A staining relative to unstained controls. **h,** Representative flow cytometry plots illustrating P2RY12 and CLEC7A expression in microglia from APP^WT^ and APP^SAA^ mice. **i,** Relative proportions of P2RY12^low^CLEC7A^low^ (Q1), P2RY12^low^CLEC7A^high^ (Q2), P2RY12^high^CLEC7A^high^ (Q3), and P2RY12^high^CLEC7A^low^ (Q4) microglial phenotypes in the cortex and hippocampus of APP^WT^ and APP^SAA^ mice. Statistical comparisons for (**d**) were performed using two-way ANOVA with Tukey’s multiple-comparisons test; Statistical comparisons for (**c**), (**f**) and (**i**) were performed using Welch’s t-test, \**p* < 0.05, \*\*\**p* <0.001, \*\*\*\**p <* 0.0001, bars represent mean ± SD.

**Supplementary Fig. 4:**
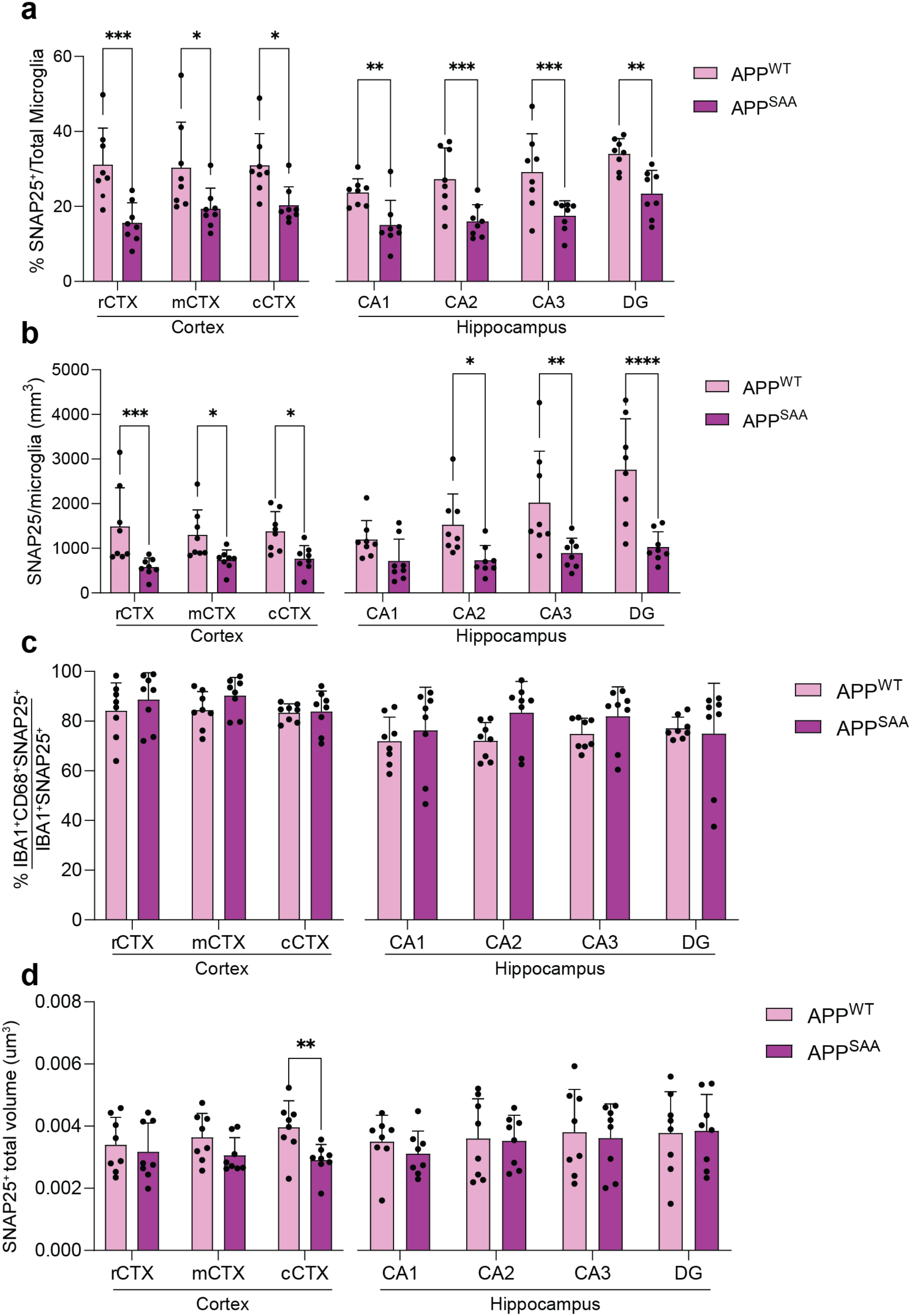
Subregional analysis of SNAP25-containing microglia, lysosomal localization, and tissue SNAP25. **a,** Proportion of SNAP25-positive microglia across rostral (rCTX), middle (mCTX), and caudal (cCTX) cortical regions and CA1, CA2, CA3, and dentate gyrus (DG) hippocampal subregions of APP^WT^ and APP^SAA^ mice. **b,** SNAP25 volume per microglia across cortical and hippocampal subregions. **c,** Percent colocalization of SNAP25 with CD68 within IBA1^+^ microglia in rostral (rCTX), middle (mCTX), and caudal (cCTX) cortical regions and CA1, CA2, CA3, and dentate gyrus (DG) hippocampal subregions of APP^WT^ and APP^SAA^ mice. **d,** SNAP25 volume normalized to tissue volume across cortical and hippocampal subregions. Statistical comparisons were performed using one-way ANOVA with Tukey’s multiple-comparisons test, \**p* < 0.05, \*\**p* < 0.01, \*\*\**p* < 0.001, \*\*\*\**p* < 0.0001, bars represent mean ± SD.

**Supplementary Fig. 5:**
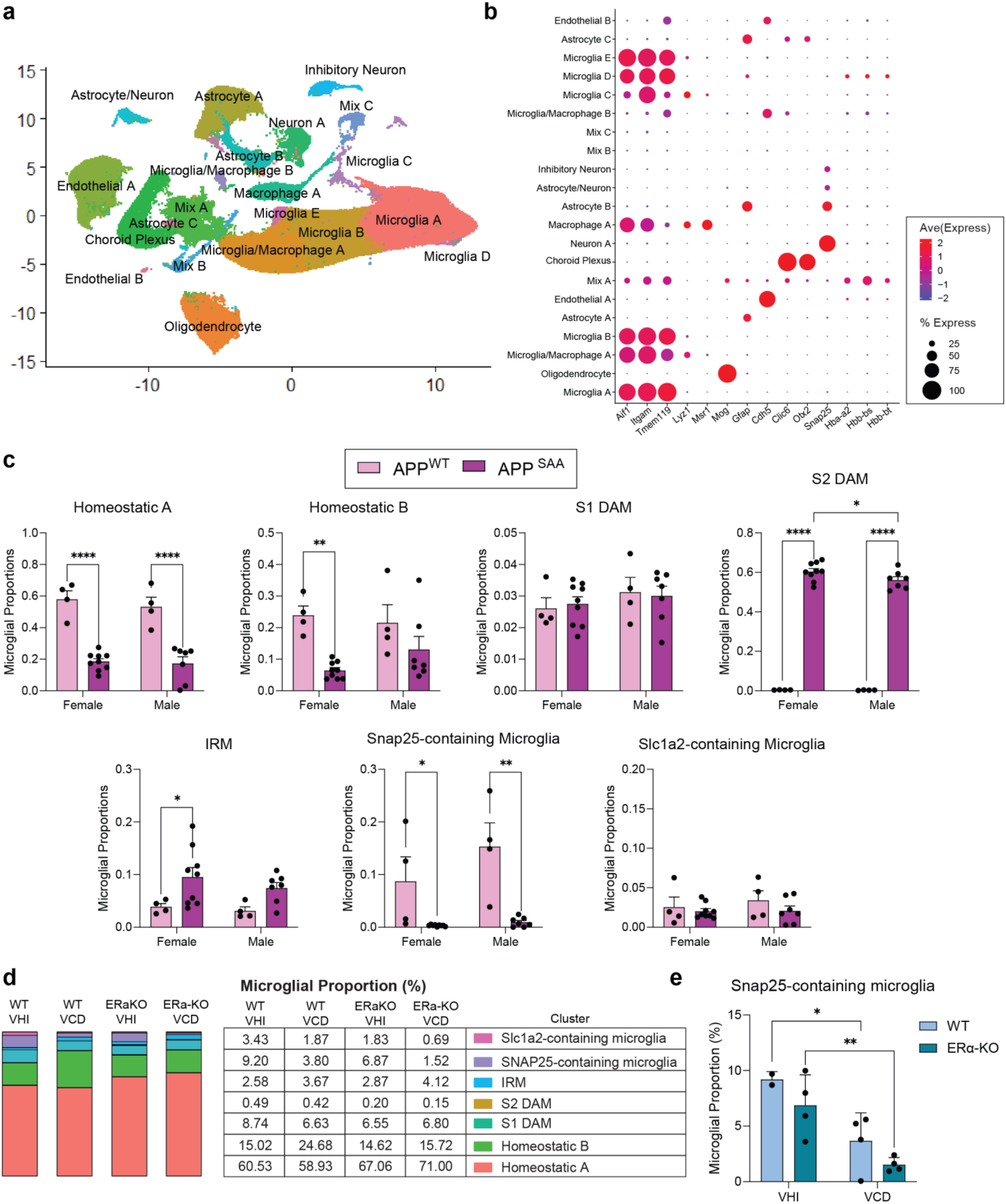
Characterization of microglial populations and molecular features of SNAP25-containing microglia. **a,** Unsupervised UMAP visualization of all cell populations identified by scRNA-seq, including microglial, neuronal, astrocytic, oligodendrocytic, endothelial, choroid plexus, and mixed cell populations. **b,** Dot plot showing expression of representative lineage-specific marker genes across identified cell populations. **c,** Proportions of Homeostatic A, Homeostatic B, S1 DAM, S2 DAM, IRM, *Snap25*-containing, and Slc1a2-containing microglial populations in female and male APP^WT^ and APP^SAA^ mice. **d,** Stacked bars showing microglial composition in wild-type (WT) and global estrogen receptor-alpha knock-out (ERα-KO) mouse models treated with vehicle (VHI; sesame oil) or 4-Vinylcyclohexene diepoxide (VCD) with the corresponding proportions (%) provided in the accompanying table. **e,** Proportion of *Snap25*-containing microglia population in WT and ERα-KO mouse models treated with VHI (sesame oil) or VCD. Statistical comparisons were performed using two-way ANOVA with Tukey’s multiple-comparisons test, \**p* < 0.05, \*\**p* < 0.01, \*\*\*\**p* < 0.0001, bars represent mean ± SD.

**Supplementary Fig. 6:**
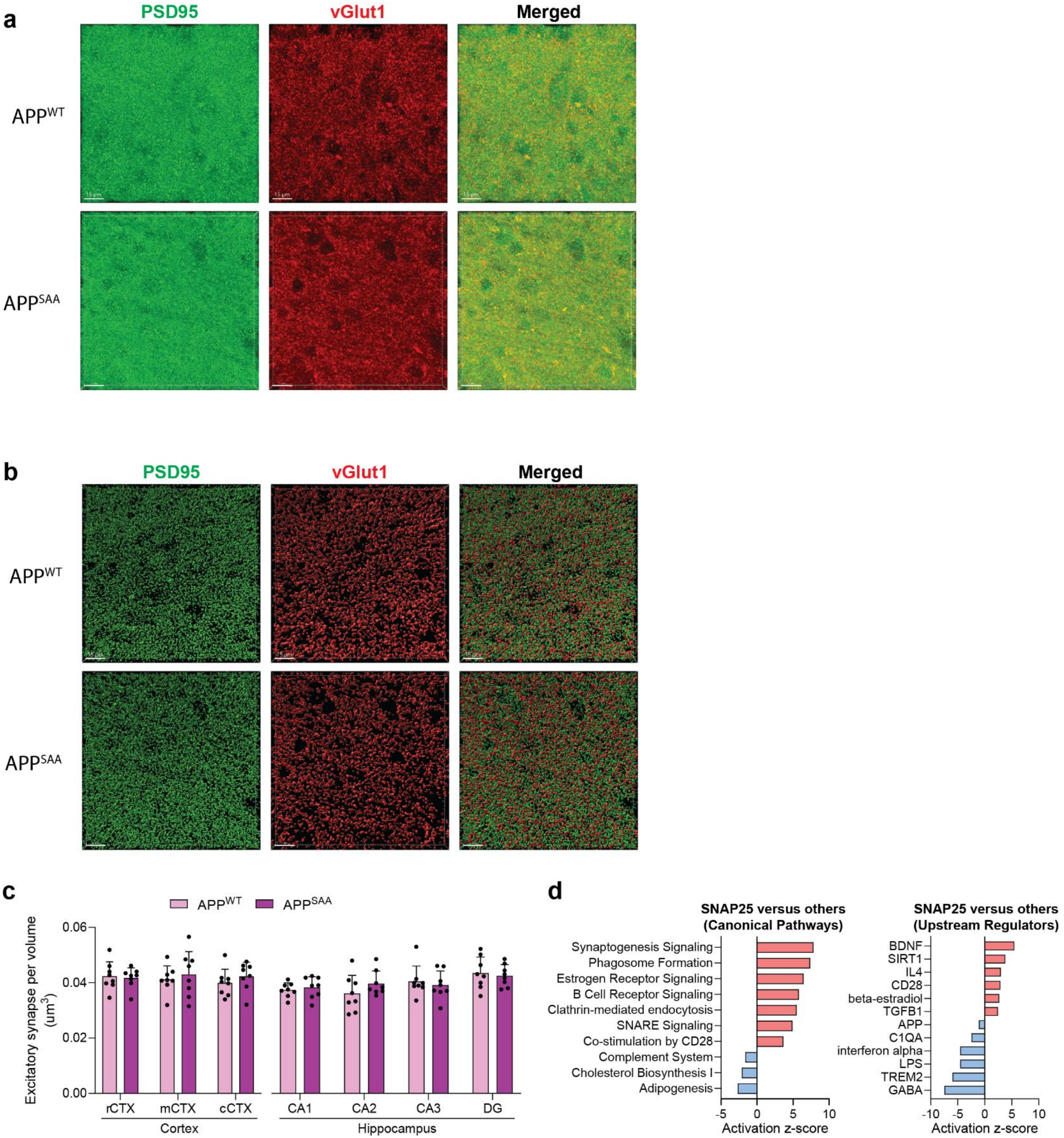
Confocal analysis of excitatory synapses and scRNA-seq pathway analysis of SNAP25 versus other microglial clusters combined. **a,** Representative confocal images and **b,** Representative three-dimensional confocal reconstruction of excitatory synapses in APP^WT^ and APP^SAA^ mice brain tissue. PSD95 (green) and vGlut1 (red) were used as postsynaptic and presynaptic markers, respectively, with their colocalization representing excitatory synapses. **c,** Excitatory synapse volume, defined by colocalization of PSD95 and vGlut1, normalized to tissue volume across cortical and hippocampal subregions. Statistical comparisons were performed using one-way ANOVA with Tukey’s multiple-comparisons test, bars represent mean ± SD. **d,** IPA of canonical pathways and upstream regulators between SNAP25 microglial cluster versus the other microglial clusters combined (|log2FC|>0.25, adj p<0.05).

**Supplementary Fig. 7:**
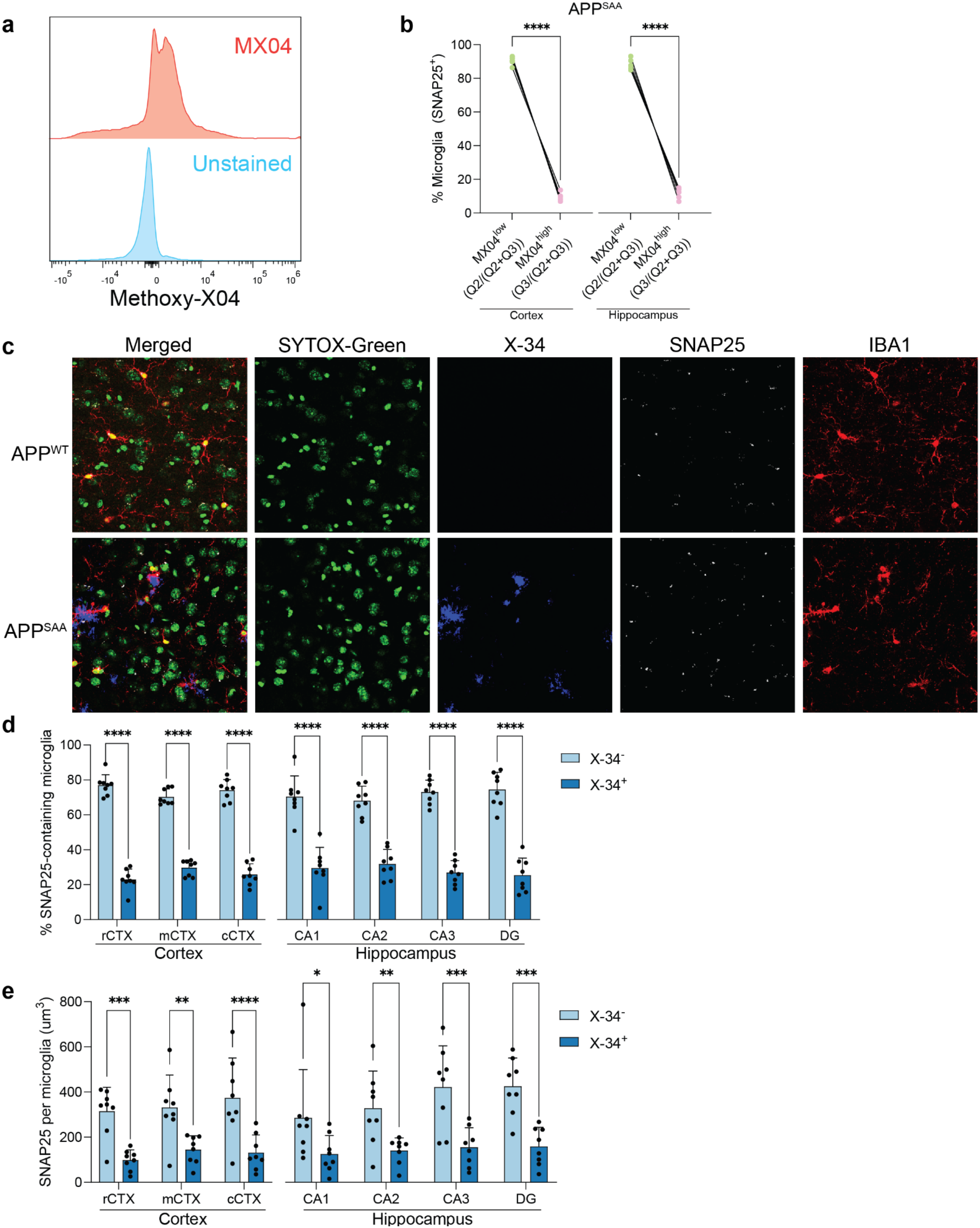
SNAP25 content is reduced in plaque-associated microglia across cortical and hippocampal subregions. **a,** Representative offset histograms showing methoxy-X04 (MX04) fluorescence in MX04-treated and unstained samples. **b,** Quantification of SNAP25^high^ microglial populations in APP^SAA^ mice, comparing MX04^low^ (Q2) and MX04^high^ (Q3) SNAP25-containing microglia in the cortex and hippocampus. **c,** Representative 40x confocal images of APP^WT^ and APP^SAA^ brain tissue showing merged channels and individual SYTOX Green, X-34, SNAP25, and IBA1 channels. **d,** Proportion of SNAP25-containing microglia among non-plaque-associated (X-34^−^) and plaque-associated (X-34^+^) microglia across rostral (rCTX), middle (mCTX), and caudal (cCTX) cortical regions and CA1, CA2, CA3, and dentate gyrus (DG) hippocampal subregions. **e,** SNAP25 volume per microglia in X-34^−^ and X-34^+^ microglia across cortical and hippocampal subregions. Statistical comparisons were performed using one-way ANOVA with Tukey’s multiple-comparisons test, \**p* < 0.05, \*\**p* < 0.01, \*\*\**p* < 0.001, \*\*\*\**p* < 0.0001, bars represent mean ± SD.

**Supplementary Fig. 8:**
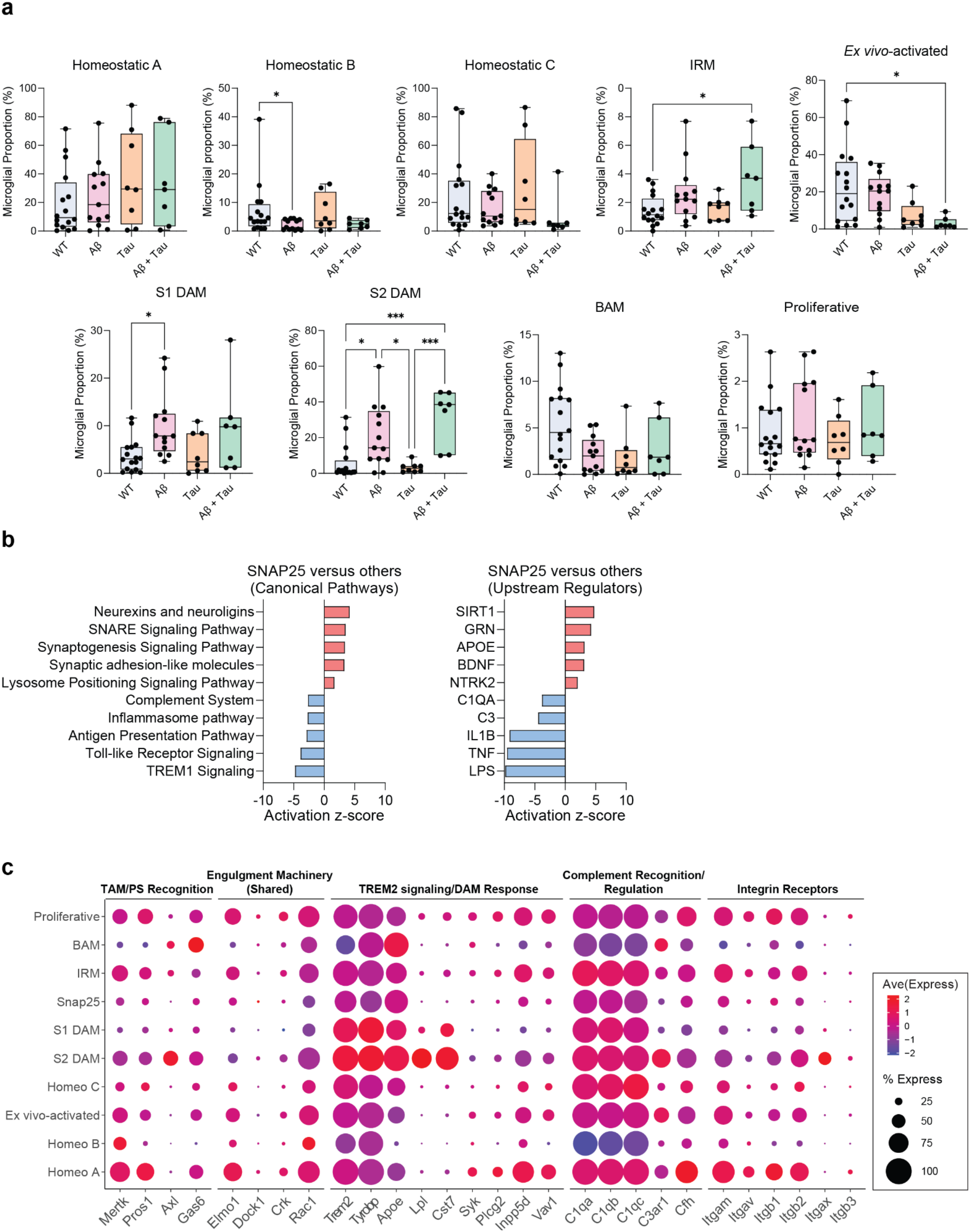
Independent scRNA-seq datasets reproduce pathology-associated microglial changes and the distinct molecular characteristics of SNAP25-containing microglia. **a,** Proportions of Homeostatic A, Homeostatic B, Homeostatic C, IRM, *ex vivo*-activated, S1 DAM, S2 DAM, border-associated macrophage (BAM), and proliferative microglial populations across wild-type (WT), amyloid-beta (Aβ), tau, and combined Aβ + tau conditions in integrated publicly available scRNA-seq datasets. Statistical comparisons were performed using one-way ANOVA with Tukey’s multiple-comparisons test, \**p <* 0.05, \*\*\**p <* 0.001, bars represent mean ± SD. **b,** IPA of canonical pathways and upstream regulators between SNAP25-containing microglia and all other microglia (adj p<0.05). Bars represent activation *z*-scores, with positive and negative values indicating predicted activation and inhibition, respectively. **c,** Dot plot showing the expression of genes involved in phosphatidylserine (PS) recognition and TAM receptor signaling, engulfment machinery, TREM2 signaling and DAM responses, complement recognition and regulation, and integrin-mediated phagocytosis across the identified microglial clusters.

## REFERENCES

1. Hong, S., et al., Complement and microglia mediate early synapse loss in Alzheimer mouse models. Science, 2016. 352(6286): p. 712–716.

2. De Schepper, S., et al., Perivascular cells induce microglial phagocytic states and synaptic engulfment via SPP1 in mouse models of Alzheimer’s disease. Nature Neuroscience, 2023.

3. Dejanovic, B., et al., Complement C1q-dependent excitatory and inhibitory synapse elimination by astrocytes and microglia in Alzheimer’s disease mouse models. Nature Aging, 2022. 2(9): p. 837–850.

4. Dejanovic, B., et al., Changes in the synaptic proteome in tauopathy and rescue of tau-induced synapse loss by C1q antibodies. Neuron, 2018. 100(6): p. 1322–1336. e7.

5. Paolicelli, R.C., et al., *Synaptic pruning by microglia is necessary for normal brain development*. science, 2011. 333(6048): p. 1456–1458.

6. Stevens, B., et al., The classical complement cascade mediates CNS synapse elimination. Cell, 2007. 131(6): p. 1164–1178.

7. Schafer, D.P., et al., Microglia sculpt postnatal neural circuits in an activity and complement-dependent manner. Neuron, 2012. 74(4): p. 691–705.

8. Kurematsu, C., et al., Synaptic pruning of murine adult-born neurons by microglia depends on phosphatidylserine. Journal of Experimental Medicine, 2022. 219(4): p. e20202304.

9. Wang, C., et al., Microglia mediate forgetting via complement-dependent synaptic elimination. Science, 2020. 367(6478): p. 688–694.

10. Nguyen, P.T., et al., Microglial remodeling of the extracellular matrix promotes synapse plasticity. Cell, 2020. 182(2): p. 388–403. e15.

11. Wake, H., et al., Resting microglia directly monitor the functional state of synapses in vivo and determine the fate of ischemic terminals. The Journal of neuroscience, 2009. 29(13): p. 3974–3980.

12. Parkhurst, C.N., et al., Microglia promote learning-dependent synapse formation through brain-derived neurotrophic factor. Cell, 2013. 155(7): p. 1596–1609.

13. Keren-Shaul, H., et al., A unique microglia type associated with restricting development of Alzheimer’s disease. Cell, 2017. 169(7): p. 1276–1290. e17.

14. Paolicelli, R.C., et al., Microglia states and nomenclature: A field at its crossroads. Neuron, 2022. 110(21): p. 3458–3483.

15. Solga, A.C., et al., *RNA*-*sequencing reveals oligodendrocyte and neuronal transcripts in microglia relevant to central nervous system disease*. Glia, 2015. 63(4): p. 531–548.

16. Lantz, C., et al., Single-cell RNA sequencing uncovers heterogenous transcriptional signatures in macrophages during efferocytosis. Scientific Reports, 2020. 10(1): p. 14333.

17. Aguzzi, A., B.A. Barres, and M.L. Bennett, Microglia: scapegoat, saboteur, or something else? Science, 2013. 339(6116): p. 156–161.

18. Chen, Z. and B.D. Trapp, Microglia and neuroprotection. Journal of neurochemistry, 2016. 136: p. 10–17.

19. Casali, B.T. and E.G. Reed-Geaghan, Microglial function and regulation during development, homeostasis and Alzheimer’s disease. Cells, 2021. 10(4): p. 957.

20. Filipello, F., et al., The microglial innate immune receptor TREM2 is required for synapse elimination and normal brain connectivity. Immunity, 2018. 48(5): p. 979–991. e8.

21. Guffart, E. and M. Prinz, Evolution of Microglia, in Microglia: Physiology, Pathophysiology and Therapeutic Potential. 2024, Springer. p. 39–51.

22. Chechik, G., I. Meilijson, and E. Ruppin, Neuronal regulation: A mechanism for synaptic pruning during brain maturation. Neural computation, 1999. 11(8): p. 2061–2080.

23. Frost, J.L. and D.P. Schafer, Microglia: architects of the developing nervous system. Trends in cell biology, 2016. 26(8): p. 587–597.

24. Galloway, D.A., et al., Phagocytosis in the brain: homeostasis and disease. Frontiers in immunology, 2019. 10: p. 790.

25. Hagemeyer, N., et al., Microglia contribute to normal myelinogenesis and to oligodendrocyte progenitor maintenance during adulthood. Acta neuropathologica, 2017. 134(3): p. 441–458.

26. Andoh, M., et al., Exercise reverses behavioral and synaptic abnormalities after maternal inflammation. Cell reports, 2019. 27(10): p. 2817–2825. e5.

27. Sierra, A., et al., Microglia shape adult hippocampal neurogenesis through apoptosis-coupled phagocytosis. Cell stem cell, 2010. 7(4): p. 483–495.

28. Denizet, M., et al., Sensory deprivation increases phagocytosis of adult-born neurons by activated microglia in the olfactory bulb. Brain, Behavior, and Immunity, 2017. 60: p. 38–43.

29. Diaz-Aparicio, I., et al., Microglia actively remodel adult hippocampal neurogenesis through the phagocytosis secretome. The Journal of Neuroscience, 2020. 40(7): p. 1453–1482.

30. Shigemoto-Mogami, Y., et al., Microglia enhance neurogenesis and oligodendrogenesis in the early postnatal subventricular zone. The Journal of Neuroscience, 2014. 34(6): p. 2231–2243.

31. Mosher, K.I., et al., Neural progenitor cells regulate microglia functions and activity. Nature neuroscience, 2012. 15(11): p. 1485–1487.

32. Ribeiro Xavier, A.L., et al., A distinct population of microglia supports adult neurogenesis in the subventricular zone. The Journal of Neuroscience, 2015. 35(34): p. 11848–11861.

33. Matsuda, T., et al., TLR9 signalling in microglia attenuates seizure-induced aberrant neurogenesis in the adult hippocampus. Nature communications, 2015. 6(1): p. 6514.

34. Dundee, J.M., et al., *P2Y6 receptor*-*dependent microglial phagocytosis of synapses mediates synaptic and memory loss in aging*. Aging cell, 2023. 22(2): p. e13761.

35. Ye, L., et al., *Absent in melanoma 2 mediates aging*-*related cognitive dysfunction by acting on complement*-*dependent microglial phagocytosis*. Aging Cell, 2023. 22(7): p. e13860.

36. Shi, Q., et al., Complement C3-deficient mice fail to display age-related hippocampal decline. The Journal of Neuroscience, 2015. 35(38): p. 13029–13042.

37. Caleo, M., et al., The role of activity in synaptic degeneration in a protein misfolding disease, prion disease. PloS one, 2012. 7(7): p. e41182.

38. Krukowski, K., et al., Traumatic brain injury in aged mice induces chronic microglia activation, synapse loss, and complement-dependent memory deficits. International journal of molecular sciences, 2018. 19(12): p. 3753.

39. Sellgren, C.M., et al., Increased synapse elimination by microglia in schizophrenia patient-derived models of synaptic pruning. Nature neuroscience, 2019. 22(3): p. 374–385.

40. Michailidou, I., et al., *Complement C 1q*-*C 3–associated synaptic changes in multiple sclerosis hippocampus*. Annals of neurology, 2015. 77(6): p. 1007–1026.

41. Werneburg, S., et al., Targeted complement inhibition at synapses prevents microglial synaptic engulfment and synapse loss in demyelinating disease. Immunity, 2020. 52(1): p. 167–182. e7.

42. Mosher, K.I. and T. Wyss-Coray, Microglial dysfunction in brain aging and Alzheimer’s disease. Biochemical pharmacology, 2014. 88(4): p. 594–604.

43. Rajendran, L. and R.C. Paolicelli, Microglia-mediated synapse loss in Alzheimer’s disease. The Journal of neuroscience, 2018. 38(12): p. 2911–2919.

44. Hansen, D.V., J.E. Hanson, and M. Sheng, Microglia in Alzheimer’s disease. Journal of Cell Biology, 2018. 217(2): p. 459–472.

45. Sierksma, A., et al., *Novel Alzheimer risk genes determine the microglia response to amyloid*-*β but not to TAU pathology*. EMBO molecular medicine, 2020. 12(3): p. EMMM201910606.

46. Wightman, D.P., et al., Largest GWAS (N= 1,126,563) of Alzheimer’s disease implicates microglia and immune cells. MedRxiv, 2020: p. 2020.11. 20.20235275.

47. Sun, N., et al., Human microglial state dynamics in Alzheimer’s disease progression. Cell, 2023. 186(20): p. 4386–4403. e29.

48. Efthymiou, A.G. and A.M. Goate, Late onset Alzheimer’s disease genetics implicates microglial pathways in disease risk. Molecular neurodegeneration, 2017. 12(1): p. 43.

49. Guzman-Martinez, L., et al., Neuroinflammation as a common feature of neurodegenerative disorders. Frontiers in pharmacology, 2019. 10: p. 1008.

50. Heneka, M.T., et al., Neuroinflammation in Alzheimer’s disease. The Lancet Neurology, 2015. 14(4): p. 388–405.

51. Srinivasan, K., et al., Alzheimer’s patient microglia exhibit enhanced aging and unique transcriptional activation. Cell reports, 2020. 31(13).

52. Sobue, A., et al., Microglial gene signature reveals loss of homeostatic microglia associated with neurodegeneration of Alzheimer’s disease. Acta neuropathologica communications, 2021. 9(1): p. 1.

53. Frigerio, C.S., et al., The major risk factors for Alzheimer’s disease: age, sex, and genes modulate the microglia response to Aβ plaques. Cell reports, 2019. 27(4): p. 1293–1306. e6.

54. Dissing-Olesen, L., et al., FEAST: A flow cytometry-based toolkit for interrogating microglial engulfment of synaptic and myelin proteins. Nature Communications, 2023. 14(1): p. 6015.

55. Brioschi, S., et al., Detection of synaptic proteins in microglia by flow cytometry. Frontiers in molecular neuroscience, 2020. 13: p. 149.

56. Tufan, T., et al., Rapid unleashing of macrophage efferocytic capacity via transcriptional pause release. Nature, 2024. 628(8007): p. 408–415.

57. Morioka, S., et al., Efferocytosis induces a novel SLC program to promote glucose uptake and lactate release. Nature, 2018. 563(7733): p. 714–718.

58. Cox, J.E., et al., Female microglia show heightened responses to aging and amyloid pathology in mice and humans. bioRxiv, 2026: p. 2026.10. 13.758897.

59. Tasic, B., et al., Shared and distinct transcriptomic cell types across neocortical areas. Nature, 2018. 563(7729): p. 72–78.

60. Zeisel, A., et al., Cell types in the mouse cortex and hippocampus revealed by single-cell RNA-seq. Science, 2015. 347(6226): p. 1138–1142.

61. Ocañas, S.R., et al., Chromosomal and gonadal factors regulate microglial sex effects in the aging brain. Brain research bulletin, 2023. 195: p. 157–171.

62. Ocañas, S.R., et al., Minimizing the ex vivo confounds of cell-isolation techniques on transcriptomic and translatomic profiles of purified microglia. Eneuro, 2022. 9(2).

63. Marsh, S.E., et al., Dissection of artifactual and confounding glial signatures by single-cell sequencing of mouse and human brain. Nature neuroscience, 2022. 25(3): p. 306–316.

64. Crowley, G., et al., C1q and immunoglobulins mediate activity-dependent synapse loss in the adult brain. Science, 2026. 393(6807): p. eadv1219.

65. Shi, Q., et al., Complement C3 deficiency protects against neurodegeneration in aged plaque-rich APP/PS1 mice. Sci Transl Med, 2017. 9(392).

66. Maier, M., et al., Complement C3 deficiency leads to accelerated amyloid beta plaque deposition and neurodegeneration and modulation of the microglia/macrophage phenotype in amyloid precursor protein transgenic mice. J Neurosci, 2008. 28(25): p. 6333–41.

67. Gomez-Arboledas, A., et al., *C5aR1 signaling promotes region*-*and age*-*dependent synaptic pruning in models of Alzheimer’s disease*. Alzheimer’s & Dementia, 2024. 20(3): p. 2173–2190.

68. Salter, E.W., et al., *Microglial Pruning of Excitatory Synapses in the Hippocampus Is Complement C3*-*Independent in Physiological and Neuroinflammatory States*. Glia, 2026. 74(7): p. e70154.

69. Rueda-Carrasco, J., et al., *Microglia*-*synapse engulfment via PtdSer*-*TREM2 ameliorates neuronal hyperactivity in Alzheimer’s disease models*. The EMBO journal, 2023. 42(19): p. EMBJ2022113246.

70. Xu, S., et al., Distinct recognition of complement iC3b by integrins αXβ2 and αMβ2. Proceedings of the National Academy of Sciences, 2017. 114(13): p. 3403–3408.

71. Weinhard, L., et al., Microglia remodel synapses by presynaptic trogocytosis and spine head filopodia induction. Nature communications, 2018. 9(1): p. 1228.

72. Sipe, G., et al., Microglial P2Y12 is necessary for synaptic plasticity in mouse visual cortex. Nat Commun 7: 10905. 2016.

73. Chung, W.-S., et al., Astrocytes mediate synapse elimination through MEGF10 and MERTK pathways. Nature, 2013. 504(7480): p. 394–400.

74. Gosselin, D., et al., An environment-dependent transcriptional network specifies human microglia identity. Science, 2017. 356(6344): p. eaal3222.

75. Bohlen, C.J., et al., Diverse requirements for microglial survival, specification, and function revealed by defined-medium cultures. Neuron, 2017. 94(4): p. 759–773. e8.

76. Majumdar, A., et al., Activation of microglia acidifies lysosomes and leads to degradation of Alzheimer amyloid fibrils. Molecular biology of the cell, 2007. 18(4): p. 1490–1496.

77. Majumdar, A., et al., Degradation of Alzheimer’s amyloid fibrils by microglia requires delivery of ClC-7 to lysosomes. Molecular biology of the cell, 2011. 22(10): p. 1664–1676.

78. Nugent, A.A., et al., TREM2 regulates microglial cholesterol metabolism upon chronic phagocytic challenge. Neuron, 2020. 105(5): p. 837–854. e9.

79. Marschallinger, J., et al., Lipid-droplet-accumulating microglia represent a dysfunctional and proinflammatory state in the aging brain. Nature neuroscience, 2020. 23(2): p. 194–208.

80. Haney, M.S., et al., APOE4/4 is linked to damaging lipid droplets in Alzheimer’s disease microglia. Nature, 2024. 628(8006): p. 154–161.

81. Guldner, I.H., et al., Ageing promotes microglial accumulation of slow-degrading synaptic proteins. Nature, 2026: p. 1–12.

82. Mrdjen, D., et al., Spatial proteomics of Alzheimer’s disease-specific human microglial states. Nat Immunol, 2025. 26(8): p. 1397–1410.

83. Janovic, S.R., et al., VCD-induced estropause fails to enhance responsiveness to 17α-estradiol in adult female mice. GeroScience, 2026: p. 1–16.

84. Fleming, S.J., et al., Unsupervised removal of systematic background noise from droplet-based single-cell experiments using CellBender. Nature methods, 2023. 20(9): p. 1323–1335.

85. Butler, A., et al., Integrating single-cell transcriptomic data across different conditions, technologies, and species. Nat Biotechnol, 2018. 36(5): p. 411–420.

86. McGinnis, C.S., L.M. Murrow, and Z.J. Gartner, DoubletFinder: doublet detection in single-cell RNA sequencing data using artificial nearest neighbors. Cell systems, 2019. 8(4): p. 329–337. e4.

87. Cox, J.E., et al., Flow Cytometry Analysis of Microglial Phenotypes in the Murine Brain During Aging and Disease. Bio-protocol, 2024. 14(12).

88. Thomas, A.L., et al., Naturally-aged microglia exhibit phagocytic dysfunction accompanied by gene expression changes reflective of underlying neurologic disease. Scientific reports, 2022. 12(1): p. 19471.

89. Cerf, E., et al., Antiparallel β-sheet: a signature structure of the oligomeric amyloid β-peptide. Biochemical Journal, 2009. 421(3): p. 415–423.

90. Matera, A., A.C. Compagnion, and R.C. Paolicelli, Protocol to assess engulfment and degradation of synaptosomes by murine microglia in vitro. STAR Protoc, 2025. 6(3): p. 103936.

91. Wang, Z., et al., Early life high fructose impairs microglial phagocytosis and neurodevelopment. Nature, 2025. 644(8077): p. 759–768.

92. Layman, E., J.M. Parrott, and H.Y. Lee, Protocol for assessing phagocytosis activity in cultured primary murine microglia. STAR Protoc, 2022. 3(4): p. 101881.

93. Lian, H., E. Roy, and H. Zheng, Protocol for Primary Microglial Culture Preparation. Bio Protoc, 2016. 6(21).

94. Milner, M., et al., Isolation and culture of pure adult mouse microglia and astrocytes for in vitro characterization and analyses. STAR Protoc 3: 101295. 2022.

95. Blasi, E., et al., Immortalization of murine microglial cells by a v-raf/v-myc carrying retrovirus. Journal of neuroimmunology, 1990. 27(2-3): p. 229–237.

96. Bocchini, V., et al., An immortalized cell line expresses properties of activated microglial cells. Journal of neuroscience research, 1992. 31(4): p. 616–621.

